# Widespread but not universal productivity declines in Northeast Atlantic fish stocks

**DOI:** 10.64898/2026.11.30.770161

**Authors:** Max Lindmark, Laurence T. Kell, Christopher A. Griffiths, Massimiliano Cardinale

**Affiliations:** Swedish University of Agricultural Sciences, Department of Aquatic Resources, Sweden; Centre for Environmental Policy, Imperial College London, London, UK

**Keywords:** Dynamic reference points, productivity, fisheries, global change

## Abstract

The productivity of fish stocks depends on growth, maturation, natural mortality, and recruitment, and therefore varies with environmental conditions and fishing pressure. Changes in productivity are often inferred from aggregate metrics, such as surplus production or yield, or from a single process, such as recruitment. We instead used the inputs of 79 Northeast Atlantic age-structured stock assessments and a fitted Beverton-Holt stock-recruitment relationship to re-project each stock without fishing from 1959 to 2021. The resulting dynamic unfished spawning-stock biomass (*B*_0_) integrates all processes, does not depend on the fishery’s selection pattern, and can be decomposed by letting one process vary at a time. In stocks where all demographic inputs vary over time, recruitment deviations accounted for 54% of the change in *B*_0_ between the late 1990s and late 2010s, natural mortality for 32%, weight-at-age for 10% and maturity for 4%. A hierarchical generalized additive model revealed a shared trend that peaked from around 1980 to the early 1990s and declined thereafter, with the strongest decline in North Sea and Celtic Seas stocks. Of the 75 stocks with data spanning 1995 to 2019, 43 (57%) showed a credible decline and 22 (29%) a credible increase (median change −14.0%). Mean fishing mortality was weakly but significantly associated with more negative trends. Sea surface temperature effects could not be separated from temporal trends. These results show widespread declines in productivity, but also increases, particularly around Iceland, the Faroes and Greenland. Productivity should therefore not be treated as a fixed property of fish stocks.

## Introduction

Marine capture fisheries provide a critical source of protein and livelihoods worldwide, and their sustainable exploitation depends on reference points that are used to set catch limits and evaluate stock status (FAO 1996, Hilborn 2020, Winker *et al*. 2026). Reference points such as the Maximum Sustainable Yield (MSY) are a function of a stock’s productivity, because the underlying demographic processes of growth, maturation, natural mortality, and recruitment collectively determine how much biomass a stock can be expected to produce. As a stock’s productivity responds to both the environmental conditions and the fishing pressure it has been exposed to, a reference point based on an earlier demographic regime may no longer describe the current state of the stock being managed (Vert-pre *et al*. 2013, Hebert *et al*. 2025, Winker *et al*. 2026). Detecting whether productivity has changed, and which demographic processes drive its variation, is therefore important both for setting reference points and for simulating how stocks will respond to future management.

Indeed, a growing number of studies have estimated time-varying productivity across fish stocks. These often found declines associated with warming, but the strength and direction of the responses differ among species and regions. A common approach for estimating time-varying productivity is to use surplus production models, which express productivity either as surplus production relative to stock biomass or as MSY estimated from the fitted model. Free *et al*. (2019) used temperature-dependent surplus production models to quantify the impact of warming on the productivity of 235 populations across 124 species and 38 ecoregions. They found that 9 populations had significant positive and 19 significant negative responses (together making up 12% of the populations studied), and that the direction and magnitude of the response was explained by ecoregion, taxonomy, life history, and exploitation history. Ma *et al*. (2026) found signs of an overall decline in productivity across 710 stocks between 1980 and 2022 (but with large stock-specific and regional differences). Temperature and chlorophyll concentration affected the productivity of about half of the stocks for which these effects were tested. Mildenberger *et al*. (2020) estimated a strong decline in MSY for Eastern Baltic cod (*Gadus morhua*) since the 1990s, and although no environmental covariates were included explicitly, the estimated trajectory matched the decline in cod condition from the mid-1990s and known ecosystem changes in the Baltic Sea, such as the decline of sprat (*Sprattus sprattus*), the expansion of hypoxic areas, and increased parasite infestation. More recently, Mildenberger *et al*. (2025) found support for declining productivity, correlated with bottom temperature and salinity, in North Sea roundfish stocks over the past four decades, whereas plaice (*Pleuronectes platessa*) and sole (*Solea solea*) showed no long-term trend. Surplus production models are practical because they integrate the effects of growth, maturation, recruitment, and natural mortality into a single production function, which avoids having to estimate these processes separately (Ma *et al*. 2026). However, because these rates are not modelled separately, the estimated productivity cannot be decomposed into their contributions.

Other studies have used stock-recruitment models to express productivity as the maximum number of recruits produced per unit of spawning biomass. Britten *et al*. (2016) reported declining recruitment capacity in a global meta-analysis of 262 stocks, with strong negative trends in the North Atlantic but comparatively weak patterns in the North Pacific. Similarly, Tableau *et al*. (2019) found time-varying productivity in 15 of 25 stocks on the Northeast US shelf, with a predominantly declining trend since the 1980s. These studies isolate a single demographic process (recruitment), and therefore say nothing about how growth, maturation, or natural mortality have changed. Moreover, changes in these other processes can be misattributed to recruitment when they are not modelled (Robertson and Regular 2026).

An alternative that accounts for all demographic rates explicitly, and allows their contributions to be separated, is to calculate MSY year by year from the age-specific rates used in age-structured assessments. However, MSY and *F*_MSY_ are then calculated from yield per recruit under a given selection pattern, meaning they will change when the ages caught by the fishery change, even if the underlying biology does not (Beverton and Holt 1957, Scott and Sampson 2011, Hebert *et al*. 2025). Because selectivity can change over time, for example, through changes in gear regulations, a trend in these reference points cannot be attributed to biology alone and may partly reflect a change in how the stock is being fished. Dynamic unfished spawning-stock biomass (*B*_0_), the biomass that would have been present had there been no fishing (MacCall *et al*. 1985), avoids this problem. It has mainly been used to evaluate stock status (Berger 2019, Eddy *et al*. 2023), but its time series can also reveal general changes in stock productivity (Methot *et al*. 2025). It is reconstructed from the same age-specific demographic rates (weight-at-age, maturity, and natural mortality), combined with a fitted stock-recruitment relationship, but projected at zero fishing mortality, so selectivity does not enter the calculation. Consequently, changes in *B*_0_ reflect changes in a stock’s demographic rates rather than changes in its fishery’s selection pattern. Moreover, because *B*_0_ is calculated from these rates, its variation can also be decomposed into the contributions of each individual demographic process, similar to how the effects of individual processes on equilibrium reference points have been quantified in simulated stocks (Hebert *et al*. 2025).

In this study, we reconstruct time series of *B*_0_ from each stock’s own demographic data available from a stock assessment database spanning 79 stocks in the Northeast Atlantic (1959–2021). We decompose the change in each stock’s *B*_0_ into the contributions of growth, maturation, natural mortality, and recruitment, and quantify trends in productivity using a hierarchical generalized additive model to characterize each stock’s trajectory through time, as well as a common signal across stocks. Lastly, we ask whether Sea Surface Temperature (SST), life-history traits, and historical fishing pressure explain among-stock differences in trajectories.

## Methods

### Stock Assessment Database

We used a database of stock assessment inputs and outputs for 82 Northeast Atlantic stocks, compiled from the most recent ICES (International Council for the Exploration of the Sea) benchmark or update assessments, available through the R package icesdata (version 0.2.0) (ICES 2024). The database has previously been used to study age truncation, density-dependent growth, depensatory recruitment, and stock rebuilding (Griffiths *et al*. 2024, Cardinale *et al*. 2024, Albertsen *et al*. 2025, Winker *et al*. 2026). Each stock is stored as an FLStock object in the Fisheries Library in R (FLR) framework (Kell *et al*. 2007), containing annual numbers-at-age, natural mortality, maturity, weight-at-age, and fishing mortality as estimated or assumed in the assessment. All stocks are ICES Category 1 stocks, i.e., they are assessed using age-structured analytical stock assessment models. Three stocks (anf.27.3a46, cod.27.24-32 and her.27.6a7bc) were excluded from our analysis because no estimate of unfished recruitment was available, leaving 79 stocks. Stocks are referred to by their ICES stock codes (https://sid.ices.dk).

The 79 stocks comprise 26 bony fish species (14 families and nine orders) and one crustacean, *Pandalus borealis* (pra.27.3a4a), assessed using 12 age-structured assessment frameworks, most often SAM (n = 34; Nielsen and Berg 2014) and Stock Synthesis (SS3; n = 13; Methot and Wetzel 2013) (see Tables S1 and S3 in Griffiths *et al*. 2024 for stock-level details). Most stocks are in the Greater North Sea (n = 22) and Celtic Seas (n = 15) ecoregions, and nine are distributed across several ecoregions (e.g., blue whiting, *Micromesistius poutassou*, whb.27.1-91214). Time series start between 1946 and 2002 and end in 2019–2021, and the trend analyses were restricted to 1959 onwards because few stocks have data before then (n = 10).

As all demographic inputs are taken directly from the assessments, they reflect each assessment’s own assumptions. Natural mortality is time-varying in 21 stocks, age-specific but constant over time in 23, and a single value across all ages and years in the remaining 35. Maturity is time-varying in 33 stocks, and weight-at-age in 74. In 29 stocks, stock weight-at-age is set equal to catch weight-at-age in all or nearly all ages and years. These differences determine which demographic processes can contribute to variation in *B*_0_ (see below). Fishing pressure, used in a subsequent analysis, was summarised for each stock as the mean fishing mortality, calculated as mean F-at-age across all ages and all assessed years.

### Estimating time-varying unfished biomass (*B*_0_)

As our productivity metric, we use the dynamic unfished spawning-stock biomass, *B*_0_*_,t_*, reconstructed by projecting each stock sequentially through the historical assessment period for zero fishing mortality, using annual natural mortality, maturity and weight-at-age from the ICES assessments, together with a fitted stock–recruitment relationship and annual recruitment deviations. Unlike static *B*_0_, a single equilibrium value commonly used as a reference point (Berger 2019), dynamic *B*_0_ is a counterfactual trajectory, projected forward in time, of the biomass the stock would have had in each year had it never been fished (MacCall *et al*. 1985, Kell *et al*. 2026). Each year’s value therefore depends on the stock’s history, as it is made up of fish from all earlier cohorts (Methot *et al*. 2025).

To calculate *B*_0_, we fit a Beverton-Holt stock-recruitment relationship:

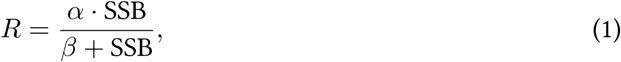

to log recruitment with normally distributed errors, for each stock via Template Model Builder (TMB) (Kristensen *et al*. 2016), implemented in FLSRTMB (version 1.1.7) (Winker and Mosqueira 2026). Rather than fitting *α* and *β* directly, the curve is reparameterized in terms of unfished recruitment (*R*_0_) and steepness (*s*), a measure of how strongly recruitment declines as spawning biomass falls, both of which have a clear biological interpretation and can be given informative priors, using FLCore (Kell *et al*. 2007):

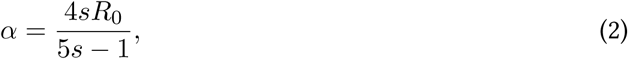

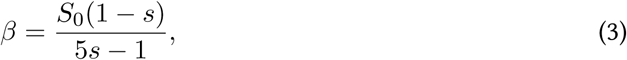

where 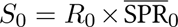 is the curve’s implied equilibrium unfished spawning biomass, and SPR_0_ is spawning-stock biomass per recruit at *F* = 0, computed for any year’s life-history-at-age schedule using spr0y() in FLSRTMB (Winker and Mosqueira 2026). We used the mean of these annual SPR_0_ values across the full assessment time series, 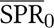, in the equations

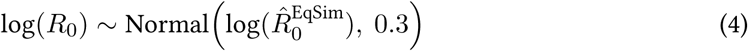

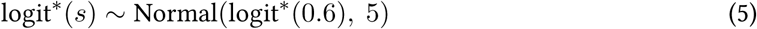

where 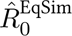 is an estimate of unfished recruitment taken from the icesdata package (ICES 2024); 0.3 and 5 are standard deviations, and 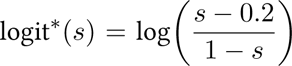 is a logit transform rescaled to the biologically plausible steepness range *s ∈* (0.2, 1), with the prior centred on the midpoint of this range (*s* = 0.6), following Winker and Mosqueira (2026).

Each year’s *B*_0_ is then obtained by projecting the population forward under *F* = 0, using that year’s natural mortality, maturity and weight-at-age (following b0dyn() in icesdata; ICES 2024). Recruitment follows the fitted stock-recruitment relationship, which is held fixed over time, plus that year’s estimated recruitment deviation. Hence, both life history and recruitment strength vary from year to year in the trajectory.

The *B*_0_ projection requires unfished numbers-at-age in the first year, which are not observed, because the first-year numbers-at-age in the assessment have already been exposed to fishing. We therefore started the projection from the unfished equilibrium numbers-at-age implied by the first year’s demographic rates:

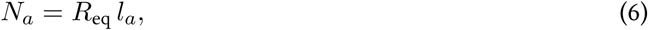

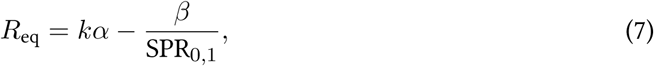

where *l_a_* is the proportion of recruits surviving natural mortality to age *a* (for the plus group, *l_A_*/(1*−e^−M_A_^*)), SPR_0,1_ is SPR_0_ for the first year’s demographic rates, and *R*_eq_ is the recruitment at which the stock-recruitment curve sustains the spawning biomass implied by SPR_0,1_. We applied a lognormal bias correction by scaling *α* by the stock’s mean recruitment deviation on the natural scale (*k*). This converts the curve, fitted to log recruitment, from median to mean recruitment, so that the starting equilibrium is not below the average recruitment in the projection (Supporting Information S4 Fig. S6). When the youngest age in the assessment is older than one, the first years up to that age are set in the same way. Supporting Information S4 compares this start with alternatives, including the one used in b0dyn() (ICES 2024), and tests the sensitivity of the results to it.

### Decomposing variability in and drivers of *B*_0_

To evaluate which demographic inputs drive *B*_0_*_,t_*, we first computed a reference trajectory with natural mortality, maturity, and weight-at-age fixed at their age-specific means over the assessment period and recruitment based on the fitted stock-recruitment curve without deviations. We then recomputed *B*_0_*_,t_* letting one input at a time vary as in the assessment (for recruitment, adding the estimated deviations), with all other inputs fixed. The difference in log(*B*_0_*_,t_*) from the reference trajectory is the variation caused by that input alone. We used these components in two ways. First, to identify which inputs drove long-term changes, we took the difference between each component’s mean over 2015–2019 and over 1995–1999, using five-year means because a single year’s value depends strongly on that year’s recruitment deviation. The four input changes summed closely to the change in the full trajectory (correlation 0.997), so they partition the total change among inputs. For the 75 stocks in the trend analysis below, we classified stocks as declining or increasing, and calculated each input’s share of the absolute change within groups of stocks sharing the same time-varying inputs (Fig. 1).

**Figure 1:**
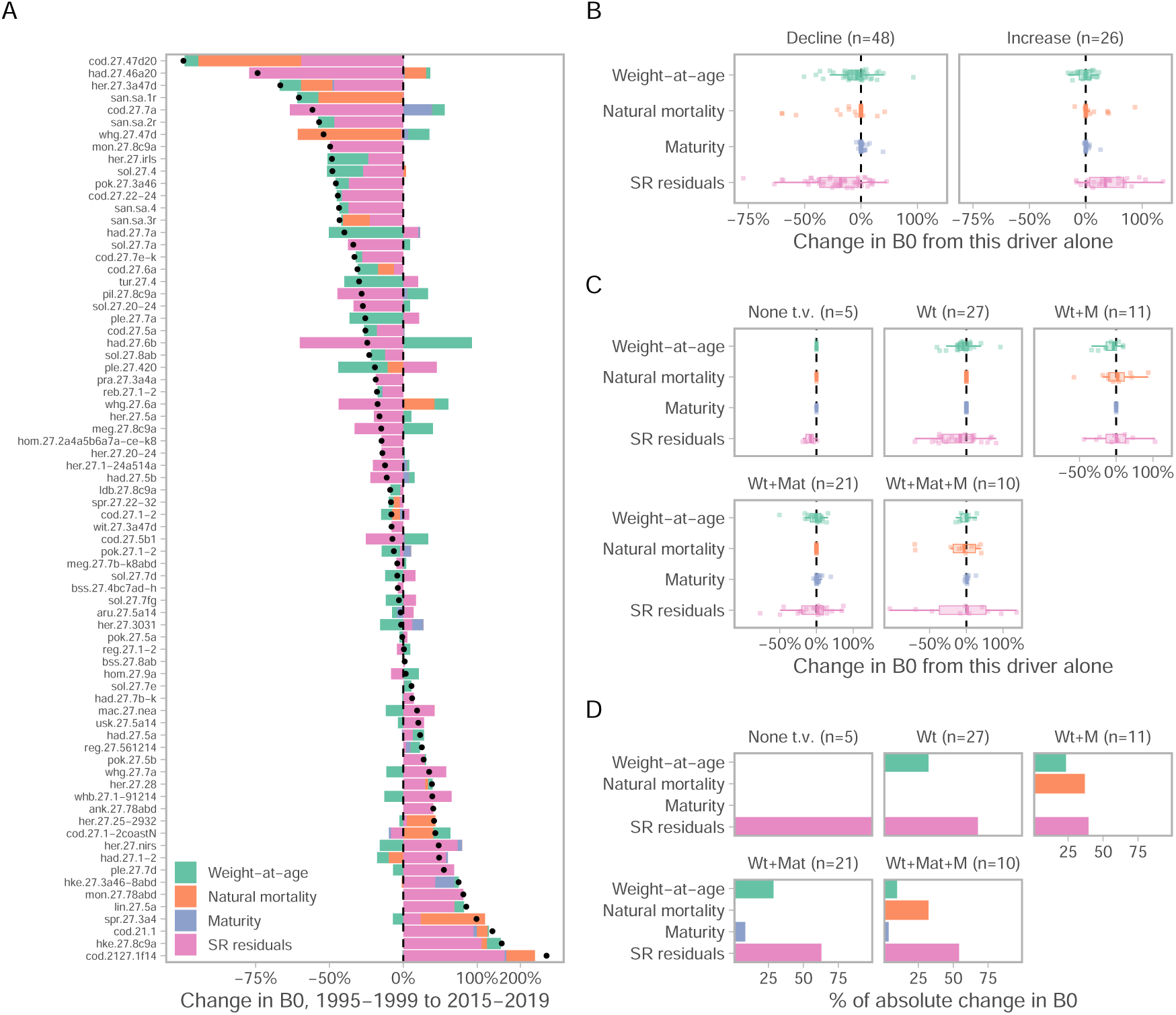
Contributions of weight-at-age, maturity, natural mortality and recruitment deviations to the change in *B*_0_ between 1995–1999 and 2015–2019. Each driver’s contribution is the percent change in *B*_0_ between the two periods when only that driver varies over time. All other inputs are held at their age-specific means, and recruitment follows the fitted stock-recruitment curve without deviations. (A) Contribution of each driver per stock (bars) and the total change (points). Stocks are ordered from the largest decline (top) to the largest increase (bottom). (B) Distribution of each driver’s contribution across stocks that declined or increased. (C) As (B), but for groups of stocks sharing the same time-varying inputs (Wt: weight-at-age, Mat: maturity, M: natural mortality; “None t.v.”: only recruitment varies). (D) Each driver’s share of the absolute change within each group. Numbers of stocks are given in parentheses.

Second, to test whether the inputs that drove the long-term change in *B*_0_*_,t_* also drive its year-to-year variation, we measured each input’s contribution to year-to-year variation in *B*_0_*_,t_* over each stock’s full series, for all 79 stocks. This contribution is the variance over time of the input’s component, as a percentage of the summed variance of the four components (Supporting Information S1 Fig. S1). Because this ignores covariation among inputs, we also calculated the ratio of the variance of the full trajectory (relative to the reference) to the summed component variances, which is near 1 when inputs contribute independently, below 1 when they offset each other, and above 1 when they reinforce each other (median 0.87).

### Analyzing temporal trends in *B*_0_

To quantify trends in productivity, we fitted a hierarchical generalized additive model (HGAM; Pedersen *et al*. 2019) to *B*_0_*_,t_* standardized within each stock by subtracting the stock’s own mean and dividing by its own standard deviation 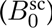. Standardizing within stocks focuses the analysis on temporal change within a stock rather than differences in absolute productivity across stocks, and gives each stock equal weight in estimating the shared trend, so that it is not dominated by a few highly variable, recruitment-driven stocks.

*B*_0,*t*_ trajectories showed a heterogeneous mix of strong and weak, and linear and non-linear, temporal patterns across stocks (Fig. 3). Hence, we modelled the temporal trend directly with penalized regression splines. We also considered SST (the annual mean over each stock’s assessment area from the CNRM-CM6-1-HR climate model, lagged by one year, since *B*_0,*t*_ largely reflects growth and survival in the preceding year) as a covariate. However, SST was correlated with year within every stock (median *r* = 0.65; Supporting Information S3 Fig. S3), so we tested whether its effect could be separated from the temporal trend. We compared the deviance explained by a model with SST alone with that of the trend model, fitted SST as a stock-specific random slope with and without the stock-specific smooth and with SST detrended against year, and regressed the HGAM residuals on SST for each stock (Supporting Information S3). Because SST effects could not be separated from the trend (see Results), we did not include SST in the model.

**Figure 2:**
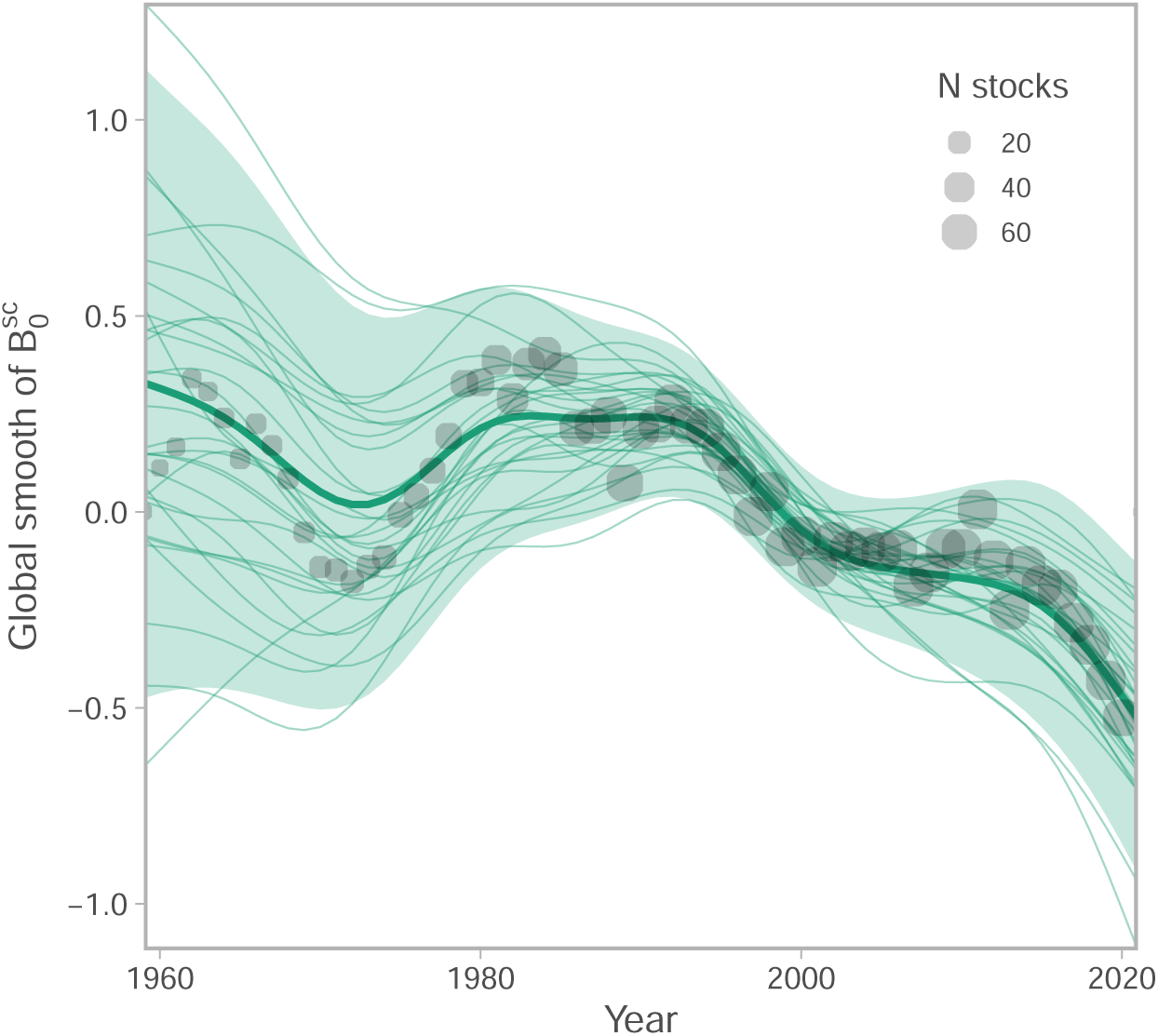
The shared (global) smooth term *f* (year*_t_*) from the primary HGAM. The point prediction is shown with a dark green line, the shaded ribbon corresponds to the 95% CI, thin lines are 30 draws from the approximate posterior of the model’s coefficients. Grey points show the raw, unweighted mean of 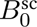 across all stocks with data in that year, sized by the number of contributing stocks, for visual comparison against the fitted shared trend and to show how unevenly stock coverage is distributed over time.

**Figure 3:**
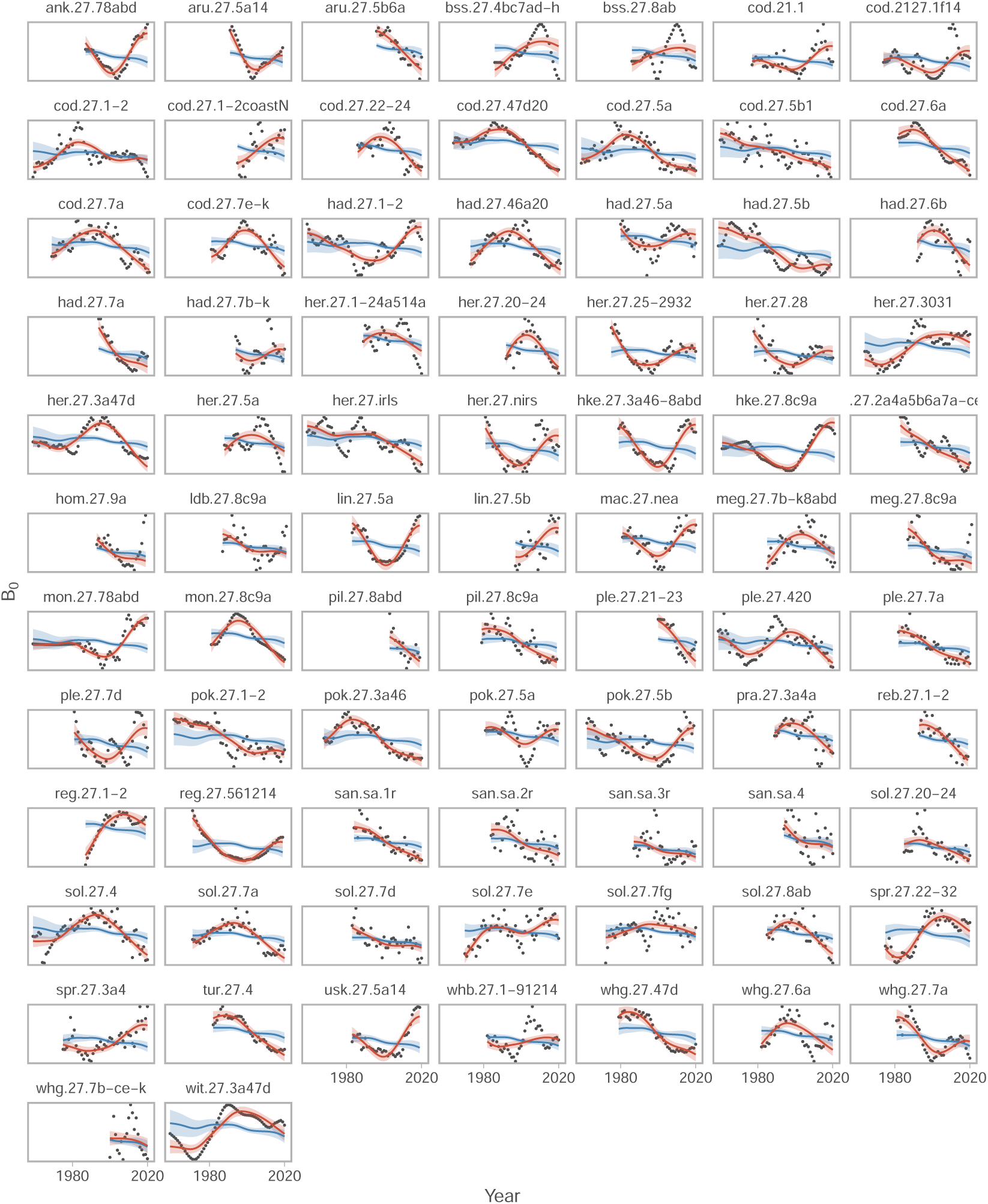
Fit of the hierarchical GAM by stock. Grey points show dynamic *B*_0,*t*_ for each of the 79 stocks. Red lines and ribbons show the model’s stock-level fitted trend and its 95% confidence interval, and blue lines and ribbons the shared smooth (Fig. 2) and its 95% confidence interval, both back-transformed from 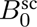 to *B*_0,*t*_ using each stock’s own mean and SD. Y-axes are scaled independently per stock and axis values are omitted.

The HGAM can be written as:

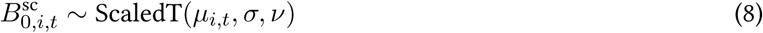

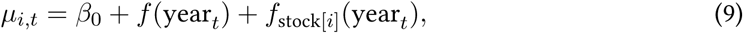

where 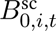 is the scaled *B*_0_ of stock *i* in year *t*, *σ* is a scale parameter, and *ν* is the degrees of freedom of a scaled *t*-distribution (Wood *et al*. 2016), chosen over a Gaussian error after residual diagnostics of randomized quantile residuals (from the R package DHARMa (Hartig 2022)) showed heavier tails than supported by a Gaussian model (*ν* = 6.2; Supporting Information S1 Fig. S2). The term *f* (year*_t_*) is a thin-plate regression spline (Wood 2003) representing a trend shared across all stocks, and *f*_stock[_*_i_*_]_(year*_t_*) is a factor-smooth interaction that lets each stock deviate from the shared trend with its own trajectory shape, with all stock-level smooths sharing a single smoothing parameter (model “GS” sensu Pedersen *et al*. 2019). Because the stock-level smooths can jointly reproduce the shared trend, we followed Pedersen *et al*. (2019) by using a second-derivative penalty for the global smooth and a first-derivative penalty for the stock-level smooths, and fewer basis functions for the stock-level smooths (*k* = 4) than for the global smooth (*k* = 12), so that the shared trend is not absorbed by the stock-level smooths. We did not include ecoregion-level smooths, because our aim was to estimate a trend shared across Northeast Atlantic stocks and because stock assessment areas do not always align with ecoregions (for a third of the stocks, at least a quarter of the sea area covered by the ICES areas in the stock definition lies outside their main ecoregion, and eight have no ecoregion covering a majority of that area). Instead, we present the estimated stock-level changes grouped by ecoregion (Fig. 4). We fit the model by restricted maximum likelihood (REML) (Wood 2011) using the R package mgcv (Wood 2017), version 1.9.4.

**Figure 4:**
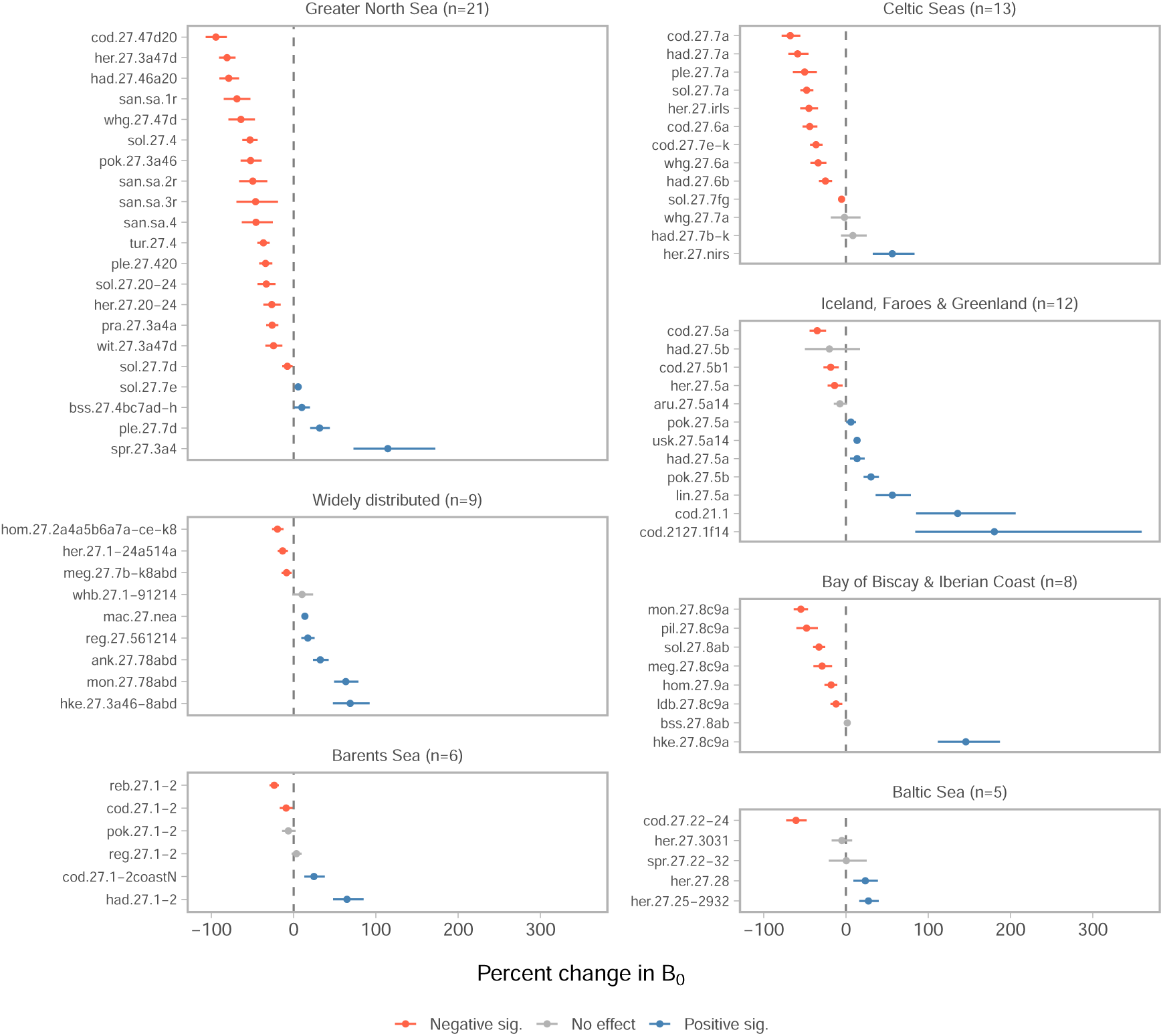
Percent change in fitted *B*_0_ between 1995 and 2019, for the 75 of 79 stocks whose assessment brackets both years, grouped by ICES ecoregion. Each stock was assigned to the ecoregion covering the largest share of its assessment area; stocks with less than half of their area in any one ecoregion are grouped as “Widely distributed”, and the Faroes, Greenland and Icelandic Waters ecoregions are combined, as are the Oceanic Northeast Atlantic (Rockall) and the Celtic Seas. Points are colored by whether the percent change in *B*_0_ has a 95% CI excluding zero (blue: significant positive; red: significant negative; grey: no effect), and the dashed line marks zero change. Within each ecoregion, stocks are ordered from the largest decline (top) to the largest increase (bottom).

### Life-history and fishing-pressure correlates of *B*_0_ change

In a secondary analysis, we related stock-specific trends to life history and fishing pressure. To do this, the fitted values of 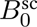 in 1995 and 2019 were, for each stock, back-transformed to *B*_0,*t*_ and converted to percent change 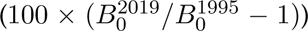. 1995 was chosen as the start because stock coverage stabilizes by then (11 stocks in 1959, 75 by 1995), and 2019 the endpoint because coverage drops sharply after it (only 67 extend to 2020 and just 6 to 2021). Stocks without data spanning this period were omitted from this secondary analysis, leaving 75 stocks.

The uncertainty in this change in *B*_0_ was obtained by simulating 2000 draws of the model coefficients from their approximate posterior distribution, ***β****^∗^ ∼ N* (***β̂***, **V*_β_***), where **V*_β_*** is corrected for smoothing parameter uncertainty (Wood 2017). Each draw was propagated through the fitted model to give simulated 1995 and 2019 predictions, back-transformed to *B*_0,*t*_, from which the percent change in *B*_0_ was computed per draw. Across these 2000 percent changes, the median is the point estimate and the 2.5th/97.5th percentiles the 95% interval. The variance of the 2000 percent changes was used to weight each stock in the regression described below, so that stocks with more precisely estimated changes had more influence.

We related this percent change in *B*_0_ to each stock’s mean fishing mortality (averaged across ages and over the stock’s full assessed history), age at maturity, asymptotic length (*L_∞_*), and the von Bertalanffy growth coefficient (*k*). Because trends in *B*_0_ differ among stocks of the same species, we used stock-level values for all predictors where possible. Age at maturity was the mean age at 50% maturity across years in each stock’s assessment (ICES 2024). *L_∞_* and *k* were estimated for each stock by fitting a von Bertalanffy growth model with RTMB (Kristensen 2026, Kristensen *et al*. 2026) to survey length-at-age data from DATRAS (ICES 2026, Mildenberger *et al*. 2026), restricted to the species and the ICES subdivisions in each stock’s assessment area (Supporting Information S2). Stocks without an accepted fit were assigned species-level values from FishLife (Thorson *et al*. 2017, Thorson 2020, Thorson *et al*. 2023), giving stock-specific estimates for 41 and species-level values for 34 of the 75 stocks. All predictors were standardized by subtracting the mean and dividing by the standard deviation, and we fit a weighted multiple linear regression, with each stock’s percent change weighted by the inverse of its simulated variance.

## Results

### Demographic drivers of change in *B*_0_

For the decomposition, we grouped stocks by whether their *B*_0_ was lower or higher in 2015–2019 than in 1995–1999 (49 and 26 of the 75 stocks, respectively). Recruitment deviations largely separated the two groups, reducing *B*_0_ by a median of 22% in decreasing stocks and increasing it by 27.5% in increasing stocks (Fig. 1A,B). Weight-at-age contributed a smaller decrease in decreasing stocks (median −5%) and no change in increasing stocks. In the 10 stocks where weight-at-age, maturity, and natural mortality all varied over time in the assessment, recruitment deviations accounted for 54% of the absolute change, natural mortality for 32%, weight-at-age for 10%, and maturity for 4%. Across all stocks, where natural mortality and maturity are often assumed constant, recruitment deviations (59%) and weight-at-age (24%) dominated (Fig. 1C,D). The same drivers dominated year-to-year variation in *B*_0_ over each stock’s full series (Supporting Information S1 Fig. S1).

### Shared temporal trend

The shared smooth of within-stock scaled *B*_0_ was relatively high at the start of the series, dipped in the early 1970s, increased to a plateau from around 1980 to the early 1990s, and declined thereafter, most steeply in the last years, to its lowest level at the end of the series (Fig. 2). The decline after the early 1990s was driven mainly by stocks in the Greater North Sea and the Celtic Seas, which together make up 47% of the 79 stocks considered in our analysis. Stock-specific deviations from the shared trend were, however, much larger than the shared component itself (Fig. 3). The fitted HGAM explained 57.2% of the deviance.

### Stock-specific change, 1995–2019

Between 1995 and 2019, 43 stocks (57%) showed a credible decrease in *B*_0_, 22 (29%) a credible increase, and 10 (13%) no statistically clear change (Fig. 4). Across stocks, the median change was −14.0%. Declines were concentrated in the Greater North Sea, where 17 of 21 stocks showed a credible decline (median −37%), the Celtic Seas (11 of 14; median −36%) and the Bay of Biscay and Iberian Coast (6 of 8; median −23%). In contrast, changes were mixed in the Barents Sea (median −2%) and the Baltic Sea (−1%), and mostly positive around Iceland, the Faroes, and Greenland (7 of 12 credible increases; median +10%) and in widely distributed stocks (5 of 9; median +14%). The largest declines were in North Sea cod (cod.27.47d20, −94%), herring (*Clupea harengus*, her.27.3a47d, −81%), haddock (*Melanogrammus aeglefinus*, had.27.46a20, −79%) and sandeel (*Ammodytes marinus*, san.sa.1r, −69%), whereas the largest increases were in the two Greenland cod stocks (cod.2127.1f14 and cod.21.1, +174% and +135%), southern hake (*Merluccius merluccius*, hke.27.8c9a, +146%) and sprat (spr.27.3a4, +113%). Stocks of the same species did not necessarily change in the same direction. For example, all four sandeel stocks declined, as did most cod (8 of 11) and sole (6 of 7) stocks, whereas trends were mixed among stocks of herring (6 of 9 declined) and haddock (4 of 7 declined).

### Life-history and fishing-pressure correlates

In the weighted regression of percentage change in *B*_0_ (1995–2019), only mean fishing mortality had a statistically significant association (*β̂* = −8.15 percentage points per SD of *F*, 95% CI −15.08 to −1.22, *p* = 0.022; Fig. 5B). The effect was weak (partial *R*^2^ = 0.073), and the overall model explained little variance (adjusted *R*^2^ = 0.148). *L_∞_* (*β̂* = 0.92, *p* = 0.84), *k* (*β̂* = −4.62, *p* = 0.35), and age at maturity (*β̂* = 2.30, *p* = 0.43) showed no significant association (Fig. 5A).

**Figure 5:**
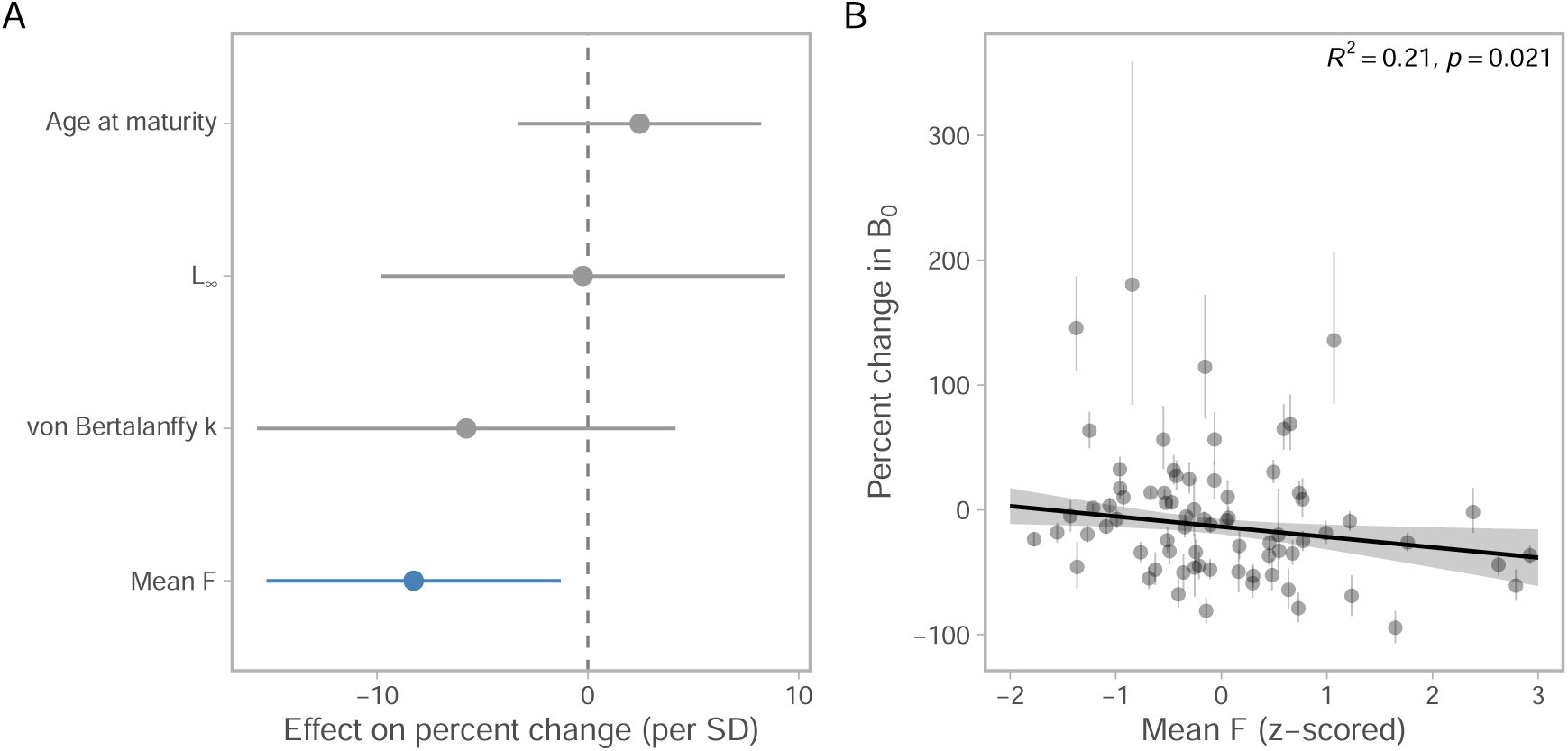
Predictors for the percent change in *B*_0_ between 1995 and 2019. (A) Coefficients (*±* 95% confidence intervals) from the weighted multiple regression of percent change in *B*_0_ on standardized mean fishing mortality, *L_∞_*, von Bertalanffy *k*, and age at maturity. The blue coefficient differs from zero (*p <* 0.05). (B) Predicted percent change in *B*_0_ as a function of mean fishing mortality, holding *L_∞_*, *k*, and age at maturity at their mean values, with its 95% confidence band. Points show each stock’s percent change and vertical lines its 95% confidence interval. The *R*^2^ is for the overall model and the *p*-value for the coefficient of mean fishing mortality.

### Sea surface temperature

A model with a single linear SST effect shared across stocks explained 1% of the deviance in *B*_0_^sc^, compared with 57.2% for the HGAM with shared and stock-specific temporal trends. As a stock-specific random slope, SST had a credible effect in none of the 79 stocks when the stock-specific smooth was included, in 42 when it was removed, and in 2 when SST was also detrended against year (Supporting Information S3 Fig. S4). In a final test, we regressed the HGAM residuals on SST, to see if SST could explain the year-to-year deviations from each stock’s fitted trend, but it did not in any of the 79 stocks (Supporting Information S3 Fig. S5).

## Discussion

In this study, we reconstructed time series of unfished spawning-stock biomass (*B*_0_) for 79 North-east Atlantic fish stocks to examine how productivity has changed over six decades. Recruitment deviations drove most of the change in *B*_0_ since the 1990s and most of its year-to-year variation. When it varied over time in the assessment, natural mortality was the second largest contributor to changes in *B*_0_. However, in most assessments, natural mortality was held constant, and instead weight-at-age was found to be the second largest contributor across stocks. The shared trend was highest from around 1980 to the early 1990s and declined thereafter, with 57% of stocks showing a credible decline and 29% a credible increase between 1995 and 2019, but differences among stocks, including stocks of the same species, were large. Stocks with a history of higher fishing mortality declined more, although this effect was weak. Together, these results suggest that productivity has declined in many, but not all, data-rich assessed fish stocks in the Northeast Atlantic.

Although *B*_0_ differs from the productivity metrics used in previous studies, e.g., surplus production models (Free *et al*. 2019, Mildenberger *et al*. 2020, 2025, Ma *et al*. 2026) and stock-recruitment models (Britten *et al*. 2016, Tableau *et al*. 2019), the results broadly agree. For example, the shared decline in *B*_0_ from the early 1990s is consistent with the predominantly declining productivity since the 1980s in stocks on the Northeast US shelf (Tableau *et al*. 2019), with the declines over the past four decades in North Sea roundfish stocks (Mildenberger *et al*. 2025), with the strong negative trends in recruitment capacity in the North Atlantic, including in European plaice and sole (Britten *et al*. 2016), and with the overall decline in productivity across 710 stocks since 1980 (Ma *et al*. 2026). One difference is that Mildenberger *et al*. (2025) found declines mainly in roundfish and no long-term trend in North Sea plaice and sole, whereas we found examples of clear declines in both. Because these approaches measure productivity in different ways and are based on different assumptions, their general agreement suggests that the shared decline in productivity of many North Atlantic stocks is not an artefact of any one method.

While there was a declining shared signal in *B*_0_, it was small relative to differences among stocks, echoing the large stock-specific and regional variability reported by Britten *et al*. (2016) and Ma *et al*. (2026). The shared decline was driven mainly by stocks in the Greater North Sea and Celtic Seas, which make up almost half of the stocks considered in our analysis. Productivity increased in 22 of the 75 stocks (29%), most commonly around Iceland, the Faroes and Greenland, where 7 of 12 stocks increased, but also in regions dominated by declines, as in North Sea sprat, whose productivity more than doubled. Such a mix of declines and increases appears to be common. Across 341 stocks with time-varying productivity in previous studies, 58% declined and 27% increased (Mildenberger *et al*. 2025), close to our estimates of 57% and 29%, respectively. Further, across 710 stocks globally, about as many stocks were found to have increased as those that had declined in productivity, although declines dominated in the Northeast Atlantic (Ma *et al*. 2026). That productivity increased in some stocks and fell in others, even within the same ecoregion, is consistent with the expectation that changes in food webs and environmental conditions will affect stocks differently. Increases may, for example, reflect better survival of young fish through reduced predation or better feeding conditions, or more fecund spawners (Tableau *et al*. 2019), but identifying the mechanisms in each stock requires stock-specific analyses.

The main driver of the change in *B*_0_ was recruitment, and declining and increasing stocks differed mainly in the direction of their recruitment deviations, which were negative in 78% of declining stocks and positive in 88% of increasing stocks (Fig. 1B). Because these deviations are measured relative to the fitted stock-recruitment relationship, the declines reflect fewer recruits than the spawning stock would be expected to produce, rather than fewer spawners. This is consistent with the declining recruitment capacity reported for North Atlantic stocks (Britten *et al*. 2016) and on the Northeast US shelf (Tableau *et al*. 2019). What causes such changes in recruitment is, however, difficult to determine. Few published environment-recruitment correlations held up when tested with new data (Myers 1998), and simulations show that unmodelled environmental effects on natural mortality can appear as spurious effects on recruitment (Robertson and Regular 2026). Moreover, because the deviations are measured around a fixed stock-recruitment curve, they cannot show whether recruitment declined through lower survival of young fish or through a lower carrying capacity of the habitat. This distinction matters for management. For example, as Kell *et al*. (2005) showed in simulations of North Sea cod, lower survival of young fish would mean the stock can sustain less fishing, whereas a lower carrying capacity would leave sustainable fishing mortality unchanged and instead lower the biomass reference points.

After recruitment deviations, weight-at-age was the second largest contributor across all stocks, although smaller than natural mortality when both varied in the assessment. This is consistent with growing evidence that somatic growth, not only recruitment, drives population fluctuations in marine fishes. For example, in simulations based on empirical growth and recruitment variability, Stawitz and Essington (2019) found that growth variation contributed more than recruitment to variation in mature biomass in two of eight fish species. Brander (2007) found that periods of declining biomass were preceded by, or coincided with, declines in mean weight-at-age in 10 of 15 North Atlantic cod stocks, and in northern Gulf of St. Lawrence cod, a clear decline in growth and condition reduced surplus production per capita to zero in the mid-1980s, making the stock more vulnerable to the sustained fishing pressure that preceded its collapse (Dutil *et al*. 1999). Weight-at-age is governed by many factors, including competition for food and temperature (Oke *et al*. 2022, Bigman *et al*. 2026), and is expected to change further as the marine environment warms. Understanding these responses will therefore be important for predicting the productivity of fish stocks in future ecosystems.

We also found that fishing mortality was weakly but significantly associated with more negative *B*_0_ trajectories, which is consistent with Free *et al*. (2019), who found that populations that had experienced intense and prolonged overfishing were more likely to be negatively affected by warming. As *B*_0_ was projected without fishing, neither the removal of biomass nor the truncated age structure of fished stocks (Barnett *et al*. 2017, Griffiths *et al*. 2024) enters it directly. Any such association therefore suggests that fishing has altered the demographic rates themselves, contrary to the assumption of dynamic *B*_0_ that these rates are unaffected by fishing (Berger 2019, Methot *et al*. 2025). Possible pathways for this include selection for earlier maturation (Olsen *et al*. 2004), reduced size-at-age (Kraak *et al*. 2019), and lower recruitment, either through the depletion of local subpopulations (Cardinale *et al*. 2012) or through the loss of large individuals, which contribute disproportionately to reproductive output (Barneche *et al*. 2018). Although the effect was weak, this finding suggests that past fishing should not be ignored when evaluating drivers of changes in life history and recruitment.

Regardless of why productivity may have declined for a given stock, it has consequences for the reference points used to set catches and evaluate stock status. A common way to account for this is to estimate reference points from recent years only, which ICES recommends when trends in productivity are persistent (Hebert *et al*. 2025). However, when productivity declines, these reference points also decline. Hence, stock status can appear to improve without any increase in abundance, which can be seen as a form of shifting baseline (Pauly 1995). This was shown in simulations by Hebert *et al*. (2025), where reference points based on recent years gave the most optimistic stock status when productivity declined, and the same stock could be classified as anywhere from critical to healthy depending on the period used to estimate its reference points. Similarly, Cox *et al*. (2019) simulated a Pacific herring (*Clupea pallasii*) stock with increasing natural mortality under different fishing strategies, and compared a lower biomass limit set at 25% of dynamic unfished biomass with one set at 30% of fixed, equilibrium unfished biomass. Because the dynamic limit declined with productivity, the stock never fell below it, whereas under most fishing strategies it fell below the fixed limit. Such differences between dynamic and static reference points are largest when productivity changes in one direction rather than fluctuating (Berger 2019). Because *B*_0_ has declined persistently since the early 1990s in many of our stocks, how their reference points account for changing productivity can strongly affect their perceived status.

Our study has a few limitations, and below we describe three that we believe should be kept in mind when interpreting our results. First, our decomposition inherits the assumptions from the assessments, for example which demographic rates are allowed to vary over time. A rate that is held constant in an assessment cannot contribute to the change in *B*_0_, even if it has in fact changed. Instead, the unmodelled change in that rate may be absorbed by the process errors estimated by the assessments, such as deviations in recruitment or survival (Trochta *et al*. 2026). Natural mortality is especially relevant here, as it is held constant over time in 58 of our 79 stocks. As discussed above, unmodelled changes in natural mortality can appear as changes in recruitment, so part of the contribution we attribute to recruitment may reflect changes in natural mortality. The recruitment deviations also depend on our use of a Beverton-Holt relationship for all stocks, whereas assessments and reference-point estimation often use other forms, which could give different *B*_0_ estimates for individual stocks (see Hebert *et al*. 2025).

Second, the *B*_0_ projection requires unfished numbers-at-age in the first year, which are not observed. In our main analysis, we started from the unfished equilibrium implied by the first year’s demographic rates. The decline in *B*_0_ between 1995 and 2019 was robust to the removal of the first 10 years of each series and to alternative starting conditions, but the shared trend before about 1990 differed between the two sets of starting conditions (Supporting Information S4). The early trend is therefore less certain than the later decline. Nonetheless, the starting conditions we used performed best in a self-test, in which we restarted the projection later in each series and compared the result with the full projection.

Third, we could not reliably separate SST effects from the shared temporal trend. SST was correlated with year in every stock, stock-specific SST effects appeared only when SST could absorb the stocks’ temporal trends, and deviations from each stock’s own trend were unrelated to SST (Supporting Information S3). This does not show that temperature has no effect on productivity; only that with time series of this length, an effect acting through the trend cannot be distinguished from other processes changing over the same decades, including fishing. Tableau *et al*. (2019) reached a similar conclusion, in that SST was weakly significant over the full time series in eight of 25 stocks, but improved short-term forecasts in only three, suggesting a long-term association rather than a year-to-year effect.

## Conclusions

The productivity of Northeast Atlantic fish stocks is not fixed, but has changed over recent decades, declining in many stocks and increasing in others, mainly through changes in recruitment, and to a lesser extent natural mortality and weight-at-age. Dynamic unfished biomass offers a way to track these changes, and the demographic rates behind them, using the data already available in stock assessments. As the marine environment continues to change, understanding how recruitment, natural mortality, and growth respond to the environment and to fishing will be key to anticipating the future productivity of fish stocks, and to setting reference points that reflect what level of exploitation these stocks can sustain.

## Author contributions

Max Lindmark: Data curation, Formal analysis, Investigation, Methodology, Visualization, Writing - Original Draft, Writing - Review & Editing; Laurence T. Kell: Conceptualization, Data curation, Formal analysis, Methodology, Software, Writing - Original Draft, Writing - Review & Editing; Christopher A. Griffiths: Investigation, Methodology, Writing - Original Draft, Writing - Review & Editing; Massimiliano Cardinale: Conceptualization, Data curation, Formal analysis, Investigation, Methodology, Writing - Original Draft, Writing - Review & Editing;

## Conflicts of interest

The authors declare that they have no conflict of interest.

## Data Availability Statement

Code and data to reproduce the results are available at https://github.com/maxlindmark/stock-prod and will be archived on Zenodo upon publication.

## Funding

No specific external research funding supported this work.

## Notes

https://github.com/maxlindmark/stock-prod

### Competing Interest Statement

The authors have declared no competing interest.

