## Supporting Information for "Widespread but not universal productivity declines in Northeast Atlantic fish stocks"

### Supporting Information S1

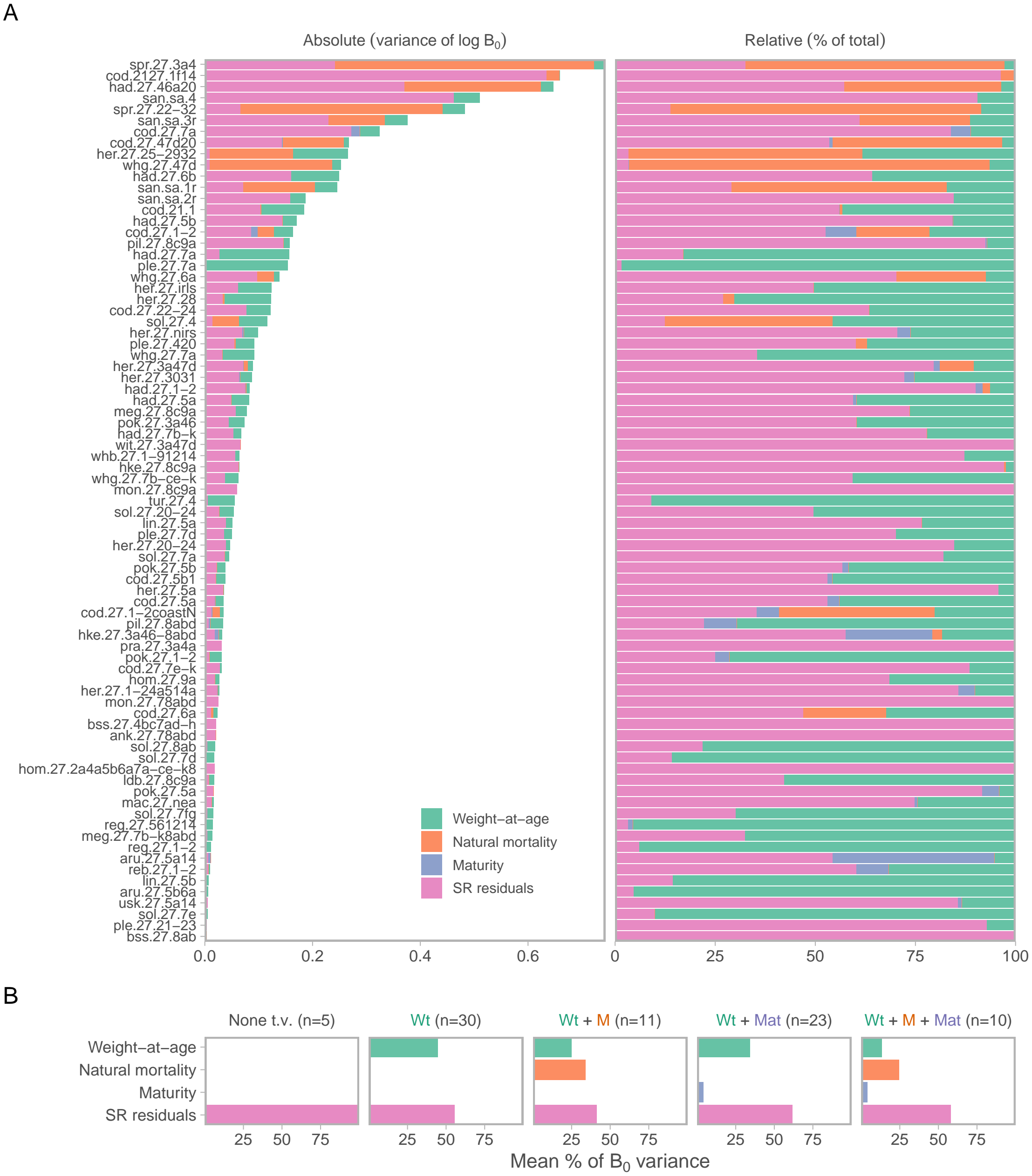


Figure S1: Partitioning of interannual variability in dynamic unfished biomass ($B_{0,t}$) among weight-at-age, maturity, natural mortality and recruitment. Each driver’s contribution is the variance over time of the difference in $\log(B_{0,t})$ between a trajectory where only that driver varies as in the assessment (for recruitment, the estimated stock-recruitment deviations) and a reference trajectory with all inputs at their age-specific time-series means and recruitment on the fitted stock-recruitment curve. (A) Contribution of each driver per stock, as absolute variance (left) and as a percentage of the summed contributions (right); stocks are ordered by total variance. (B) Mean percentage contribution of each driver within groups of stocks sharing the same time-varying inputs (Wt: weight-at-age, Mat: maturity, M: natural mortality; “None t.v.”: only recruitment varies), with the number of stocks in parentheses.

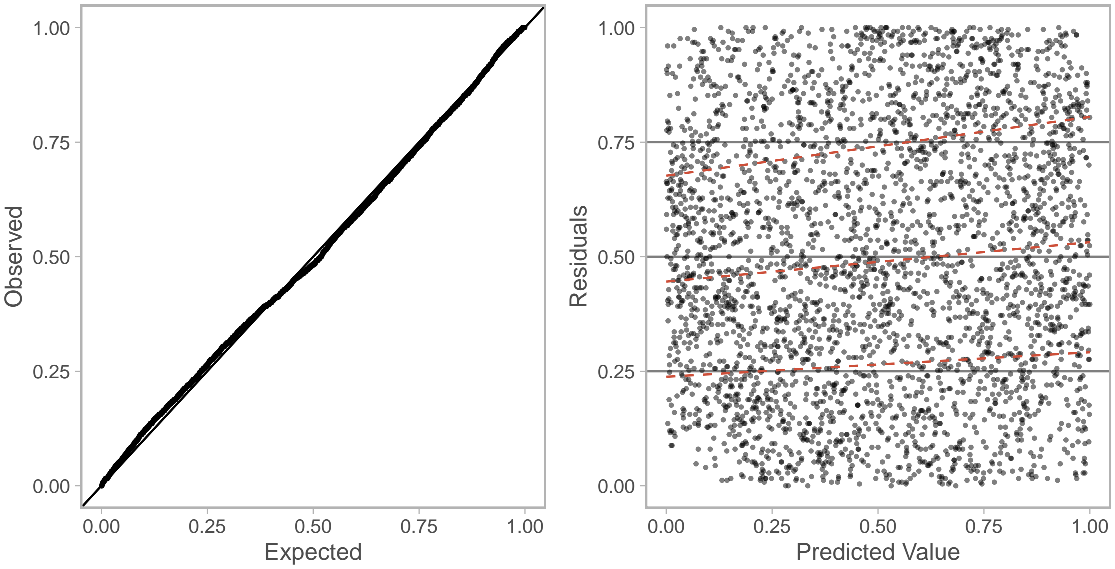


Figure S2: Diagnostic checks of the HGAM, based on randomized quantile (DHARMa-scaled) residuals (Hartig 2022), simulated from the fitted scaled-$t$ model. Left: quantile-quantile plot of the scaled residuals against their theoretical uniform distribution; points falling on the 1:1 line indicate the fitted error distribution matches the observed residual distribution. Right: scaled residuals against rank-transformed fitted values, used to check for remaining trend, heteroscedasticity, or non-uniformity across the range of fitted $B_0^{\text{sc}}$; horizontal lines mark the 0.25, 0.5, and 0.75 quantiles and the dashed red line is a quantile regression trend, which should track these reference lines closely under a correctly specified model.

### Supporting Information S2

#### Stock-specific von Bertalanffy growth parameters

FishLife (Thorson *et al.* 2017, Thorson 2020, Thorson *et al.* 2023) provides von Bertalanffy growth parameters at the species level, so all stocks of the same species share the same $L_\infty$ and $k$. Because trends in $B_0$ differ among stocks of the same species, we estimated stock-specific growth parameters from survey length-at-age data where possible.

Length-at-age data were taken from DATRAS (ICES 2026), processed with the R package `DATRASExtra` (Mildenberger *et al.* 2026). Each observation was assigned to an ICES subdivision based on its haul position, and for each stock we retained observations of the stock's species from the ICES subdivisions comprising its assessment area. Data were pooled across all survey years, giving a single, time-invariant growth curve per stock. Of the 79 stocks, 24 had no or too few survey observations (fewer than 30 observations or fewer than three ages), leaving 55 stocks for model fitting. Survey coverage of each stock's assessment area and assessment period is shown in Supporting Information S2 Fig. S1 and Fig. S2.

For each stock, we fitted the von Bertalanffy growth model

$$\hat{l}_i = L_\infty \left(1 - e^{-k(a_i - t_0)}\right), \tag{1}$$

$$\log(l_i) \sim \text{Normal}\left(\log(\hat{l}_i), \sigma^2\right), \tag{2}$$

where $l_i$ and $a_i$ are the length and age of fish $i$, $L_\infty$ is the asymptotic length, $k$ the growth coefficient, and $t_0$ the theoretical age at length zero. Models were fitted by maximum likelihood with `RTMB` (Kristensen 2026), with $L_\infty$ bounded between 0.5 and 3 times the stock's maximum observed length, $k$ between 0.01 and 2, and $t_0$ between $-10$ and 5.

Fits were rejected if the optimizer did not converge, if $L_\infty$ or $k$ were estimated at (within 2% of) their bounds, or if the Hessian was not positive definite. Some fits passed these checks but converged on unrealistically large $L_\infty$ and small $k$. We therefore also rejected fits where $L_\infty$ exceeded 1.5 times the species-level FishLife value. Of the 55 fitted stocks, 5 were rejected because parameters were estimated at their bounds and 6 because of implausible $L_\infty$, leaving 44 stocks with stock-specific growth parameters. The remaining 35 stocks were assigned FishLife species-level values. Among the 75 stocks included in the regression on percent change in $B_0$, 41 had stock-specific and 34 species-level growth parameters (Table S1).

Table S1: Von Bertalanffy growth parameters for each stock. Stock: estimated from survey length-at-age data for that stock, with 95% confidence intervals in parentheses. Species: species-level values from FishLife, used where no accepted stock-specific fit was available.

| Stock | Species | Source | $L_\infty$ (cm) | $k$ ($\text{yr}^{-1}$) |
| --- | --- | --- | --- | --- |
| san.sa.1r | *Ammodytes marinus* | Stock | 18.7 (18.3–19.1) | 0.497 (0.471–0.524) |
| san.sa.2r | *Ammodytes marinus* | Stock | 18.7 (18.3–19.1) | 0.497 (0.471–0.524) |
| san.sa.3r | *Ammodytes marinus* | Stock | 18.6 (18.3–19.0) | 0.551 (0.523–0.578) |
| san.sa.4 | *Ammodytes marinus* | Stock | 18.6 (18.3–19.0) | 0.551 (0.523–0.578) |
| aru.27.5a14 | *Argentina silus* | Species | 44.2 | 0.198 |
| aru.27.5b6a | *Argentina silus* | Species | 44.2 | 0.198 |
| usk.27.5a14 | *Brosme brosme* | Species | 80.8 | 0.133 |
| her.27.1-24a514a | *Clupea harengus* | Stock | 31.2 (31.2–31.3) | 0.443 (0.439–0.447) |
| her.27.20-24 | *Clupea harengus* | Stock | 31.3 (30.6–32.0) | 0.201 (0.190–0.213) |
| her.27.25-2932 | *Clupea harengus* | Stock | 25.0 (24.8–25.1) | 0.210 (0.205–0.215) |
| her.27.28 | *Clupea harengus* | Stock | 17.5 (16.4–18.6) | 0.217 (0.161–0.273) |
| her.27.3031 | *Clupea harengus* | Species | 30.4 | 0.337 |
| her.27.3a47d | *Clupea harengus* | Stock | 35.5 (35.4–35.6) | 0.264 (0.262–0.266) |
| her.27.5a | *Clupea harengus* | Species | 30.4 | 0.337 |
| her.27.irls | *Clupea harengus* | Stock | 35.5 (34.3–36.7) | 0.192 (0.179–0.206) |
| her.27.nirs | *Clupea harengus* | Stock | 37.0 (35.5–38.6) | 0.172 (0.157–0.186) |
| bss.27.4bc7ad-h | *Dicentrarchus labrax* | Species | 75.1 | 0.172 |
| bss.27.8ab | *Dicentrarchus labrax* | Species | 75.1 | 0.172 |
| cod.21.1 | *Gadus morhua* | Species | 104.5 | 0.165 |
| cod.2127.1f14 | *Gadus morhua* | Species | 104.5 | 0.165 |
| cod.27.1-2 | *Gadus morhua* | Species | 104.5 | 0.165 |
| cod.27.1-2coastN | *Gadus morhua* | Species | 104.5 | 0.165 |
| cod.27.22-24 | *Gadus morhua* | Species | 104.5 | 0.165 |
| cod.27.47d20 | *Gadus morhua* | Species | 104.5 | 0.165 |
| cod.27.5a | *Gadus morhua* | Species | 104.5 | 0.165 |
| cod.27.5b1 | *Gadus morhua* | Species | 104.5 | 0.165 |
| cod.27.6a | *Gadus morhua* | Species | 104.5 | 0.165 |
| cod.27.7a | *Gadus morhua* | Species | 104.5 | 0.165 |
| cod.27.7e-k | *Gadus morhua* | Species | 104.5 | 0.165 |
| wit.27.3a47d | *Glyptocephalus cynoglossus* | Stock | 41.1 (38.3–43.8) | 0.229 (0.177–0.282) |
| ldb.27.8c9a | *Lepidorhombus boscii* | Stock | 29.5 (28.6–30.4) | 0.282 (0.257–0.307) |
| meg.27.7b-k8abd | *Lepidorhombus whiffiagonis* | Stock | 48.7 (48.0–49.4) | 0.146 (0.142–0.150) |
| meg.27.8c9a | *Lepidorhombus whiffiagonis* | Stock | 38.5 (37.7–39.4) | 0.270 (0.253–0.286) |
| ank.27.78abd | *Lophius budegassa* | Stock | 78.3 (66.8–89.7) | 0.108 (0.084–0.132) |
| mon.27.78abd | *Lophius piscatorius* | Species | 137.8 | 0.109 |
| mon.27.8c9a | *Lophius piscatorius* | Species | 137.8 | 0.109 |

| Stock | Species | Source | $L_\infty$ (cm) | $k$ ($yr^{-1}$) |
| --- | --- | --- | --- | --- |
| had.27.1-2 | *Melanogrammus aeglefinus* | Species | 66.6 | 0.241 |
| had.27.46a20 | *Melanogrammus aeglefinus* | Stock | 48.5 (48.3–48.6) | 0.284 (0.282–0.286) |
| had.27.5a | *Melanogrammus aeglefinus* | Species | 66.6 | 0.241 |
| had.27.5b | *Melanogrammus aeglefinus* | Species | 66.6 | 0.241 |
| had.27.6b | *Melanogrammus aeglefinus* | Stock | 49.9 (49.6–50.2) | 0.353 (0.347–0.358) |
| had.27.7a | *Melanogrammus aeglefinus* | Species | 66.6 | 0.241 |
| had.27.7b-k | *Melanogrammus aeglefinus* | Stock | 59.2 (58.4–60.0) | 0.247 (0.240–0.254) |
| whg.27.47d | *Merlangius merlangus* | Stock | 42.6 (42.4–42.7) | 0.289 (0.287–0.292) |
| whg.27.6a | *Merlangius merlangus* | Stock | 64.2 (62.2–66.2) | 0.138 (0.131–0.145) |
| whg.27.7a | *Merlangius merlangus* | Species | 44.7 | 0.290 |
| whg.27.7b-ce-k | *Merlangius merlangus* | Stock | 50.7 (49.9–51.5) | 0.288 (0.278–0.298) |
| hke.27.3a46-8abd | *Merluccius merluccius* | Stock | 85.1 (81.9–88.3) | 0.173 (0.161–0.185) |
| hke.27.8c9a | *Merluccius merluccius* | Stock | 85.8 (81.3–90.2) | 0.132 (0.122–0.142) |
| whb.27.1-91214 | *Micromesistius poutassou* | Stock | 32.6 (32.3–33.0) | 0.345 (0.332–0.358) |
| lin.27.5a | *Molva molva* | Species | 144.9 | 0.119 |
| lin.27.5b | *Molva molva* | Species | 144.9 | 0.119 |
| pra.27.3a4a | *Pandalus borealis* | Species | 2.8 | 0.480 |
| ple.27.21-23 | *Pleuronectes platessa* | Stock | 36.5 (36.1–36.9) | 0.254 (0.247–0.260) |
| ple.27.420 | *Pleuronectes platessa* | Stock | 36.5 (36.4–36.6) | 0.277 (0.275–0.280) |
| ple.27.7a | *Pleuronectes platessa* | Stock | 31.1 (30.8–31.3) | 0.332 (0.324–0.339) |
| ple.27.7d | *Pleuronectes platessa* | Stock | 40.9 (40.4–41.4) | 0.260 (0.250–0.269) |
| pok.27.1-2 | *Pollachius virens* | Species | 115.4 | 0.129 |
| pok.27.3a46 | *Pollachius virens* | Species | 115.4 | 0.129 |
| pok.27.5a | *Pollachius virens* | Species | 115.4 | 0.129 |
| pok.27.5b | *Pollachius virens* | Species | 115.4 | 0.129 |
| pil.27.8abd | *Sardina pilchardus* | Stock | 21.1 (20.5–21.7) | 0.633 (0.538–0.728) |
| pil.27.8c9a | *Sardina pilchardus* | Stock | 21.7 (21.3–22.0) | 0.767 (0.593–0.941) |
| mac.27.nea | *Scomber scombrus* | Stock | 40.2 (40.1–40.4) | 0.278 (0.275–0.281) |
| tur.27.4 | *Scophthalmus maximus* | Stock | 49.1 (48.2–50.0) | 0.346 (0.332–0.360) |
| reb.27.1-2 | *Sebastes mentella* | Species | 45.6 | 0.092 |
| reg.27.1-2 | *Sebastes norvegicus* | Species | 45.9 | 0.096 |
| reg.27.561214 | *Sebastes norvegicus* | Species | 45.9 | 0.096 |
| sol.27.20-24 | *Solea solea* | Stock | 27.8 (27.6–28.1) | 0.610 (0.580–0.640) |
| sol.27.4 | *Solea solea* | Stock | 31.0 (30.9–31.2) | 0.439 (0.433–0.445) |
| sol.27.7a | *Solea solea* | Stock | 29.6 (29.4–29.7) | 0.496 (0.483–0.508) |
| sol.27.7d | *Solea solea* | Stock | 33.0 (32.7–33.2) | 0.390 (0.379–0.400) |
| sol.27.7e | *Solea solea* | Stock | 40.6 (40.0–41.1) | 0.242 (0.228–0.257) |
| sol.27.7fg | *Solea solea* | Stock | 35.2 (35.0–35.4) | 0.428 (0.421–0.435) |
| sol.27.8ab | *Solea solea* | Stock | 35.9 (35.5–36.3) | 0.405 (0.391–0.418) |
| spr.27.22-32 | *Sprattus sprattus* | Stock | 15.5 (15.4–15.7) | 0.242 (0.232–0.251) |

| Stock | Species | Source | $L_\infty$ (cm) | $k$ ($\text{yr}^{-1}$) |
| --- | --- | --- | --- | --- |
| spr.27.3a4 | *Sprattus sprattus* | Stock | 20.7 (20.2–21.1) | 0.191 (0.183–0.199) |
| hom.27.2a4a5b6a7a-ce-k8 | *Trachurus trachurus* | Stock | 33.6 (33.5–33.8) | 0.305 (0.300–0.310) |
| hom.27.9a | *Trachurus trachurus* | Stock | 33.0 (32.6–33.5) | 0.293 (0.279–0.307) |

### Supporting Information S3

#### Separating year and SST effects

Sea surface temperature (SST) is correlated with year within every stock (median $r = 0.65$, mean $r = 0.64$, range 0.30–0.89 across all 79 stocks, all positive; Supporting Information S3 Fig. S3).

A model with SST as a covariate but no year term explained little of the variation in $B_0^{\text{sc}}$ overall (1.0% deviance explained, vs. 57.2% for the full trend model), despite a statistically significant coefficient, while a temporal smooth flexible enough to capture the trends we observe left no residual variation for temperature to explain.

We tested the ability to separate effects of temperature and other temporal trends by fitting SST as a stock-specific random slope inside the main HGAM in two variants: once with the stock-specific factor-smooth $f_{\text{stock}[i]}(\text{year}_t)$ present as in the primary model, and once with that term removed, leaving only the shared smooth $f(\text{year}_t)$. If the stock-specific smooth is what competes with SST for shared, year-correlated signal, removing it should let SST’s random slope absorb more of that signal. With the stock-specific smooth present, no stock (0 of 79) shows a total SST effect (population-average effect plus that stock’s random deviation) with a 95% confidence interval excluding zero (Supporting Information S3 Fig. S4A). With $f_{\text{stock}[i]}(\text{year}_t)$ removed, 42 of 79 do (21 positive, 21 negative) (Supporting Information S3 Fig. S4B). We also refit the model with no $f_{\text{stock}[i]}(\text{year}_t)$ term, but with SST replaced by a detrended version, where temperature entered as the residuals from a regression of SST against year within each stock. Using this detrended covariate in the same model returned 77 of 79 stocks to a non-significant total SST effect (2 positive), with a non-significant population-average effect ($\hat{\beta} = 0.044$, 95% CI $-0.014$ to $0.101$), similar to the estimates from the model with the stock-specific year smooth (Supporting Information S3 Fig. S4C). The population-average SST effect itself stayed non-significant throughout, only the per-stock heterogeneity changed (with smooth: $\hat{\beta} = 0.014$, 95% CI $-0.023$ to $0.050$; without smooth: $\hat{\beta} = 0.000$, 95% CI $-0.090$ to $0.091$).

As a last test, we extracted the residuals from the main HGAM, representing each stock’s year-to-year deviation from its own smoothed trajectory (global and stock specific trends). We then tested, by stock, whether SST explained these residuals via simple linear regression. Because this uses residuals that already exclude the shared and stock-specific temporal trends, it tests specifi-

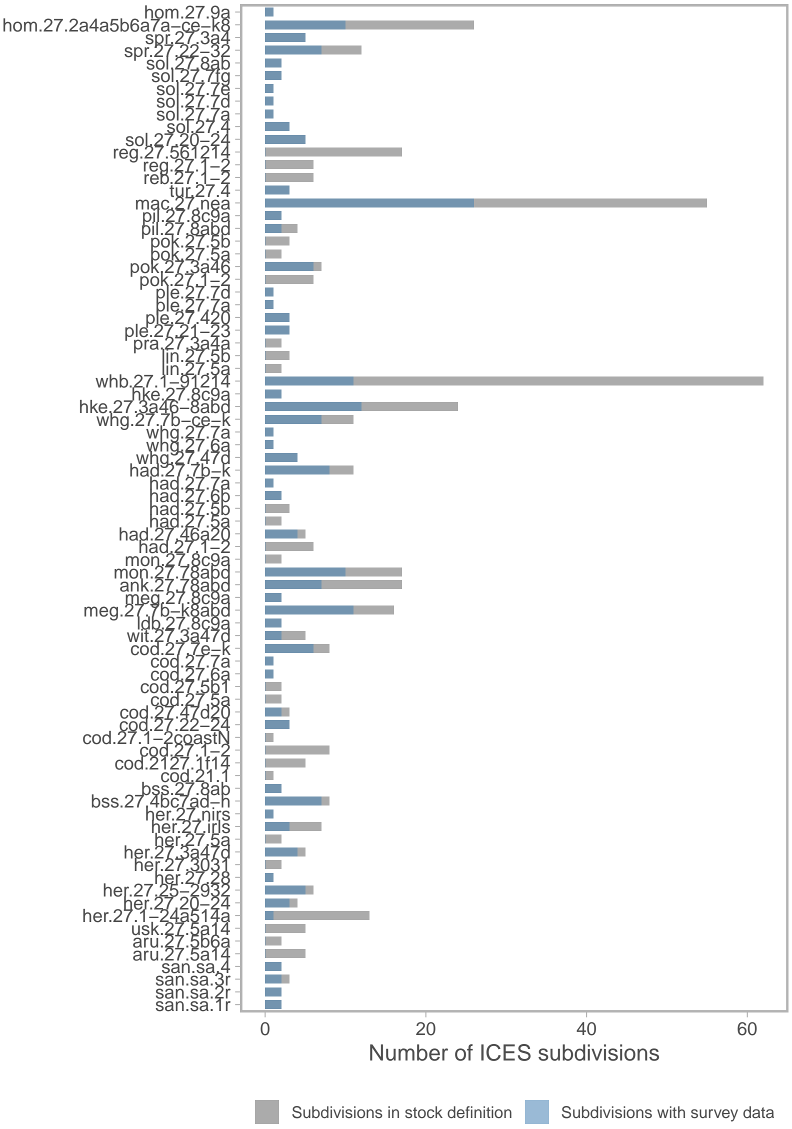


Figure S1: Spatial coverage of the survey length-at-age data used to fit stock-specific von Bertalanffy growth models. For each stock, the grey bar shows the number of ICES subdivisions in the stock’s assessment area and the blue bar the number of those subdivisions with survey length-at-age data.

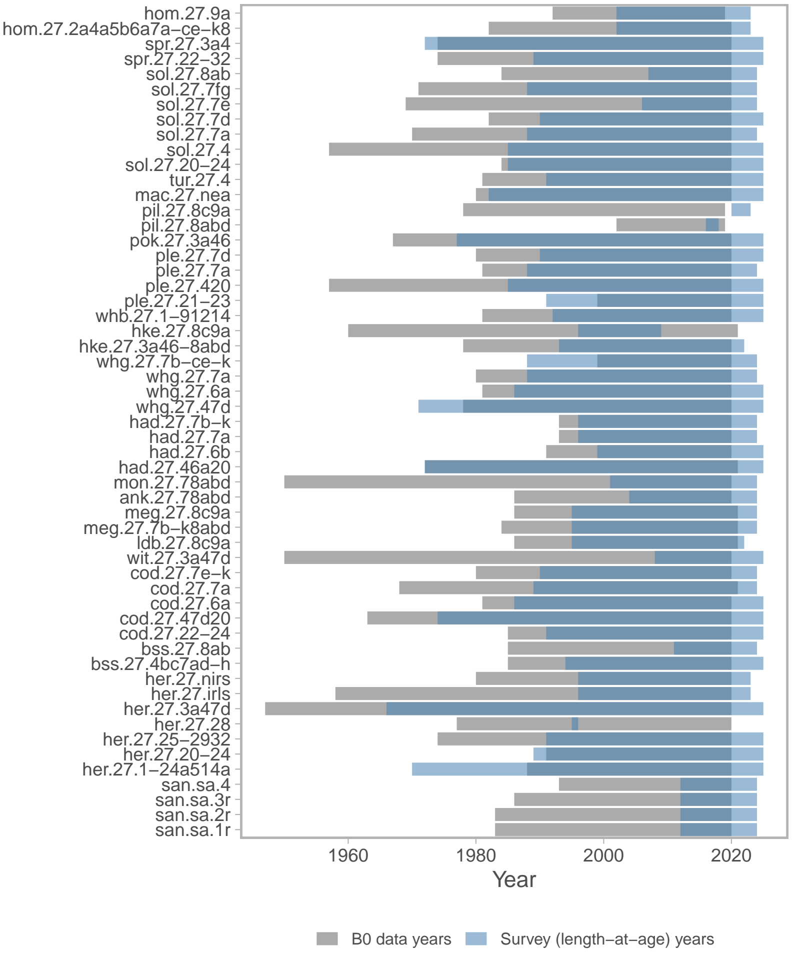


Figure S2: Temporal coverage of the survey length-at-age data used to fit stock-specific von Bertalanffy growth models (blue) compared with the years covered by each stock’s $B_0$ time series (grey). Survey data were pooled across all available years and were not restricted to the $B_0$ period. Stocks without survey data are not shown.

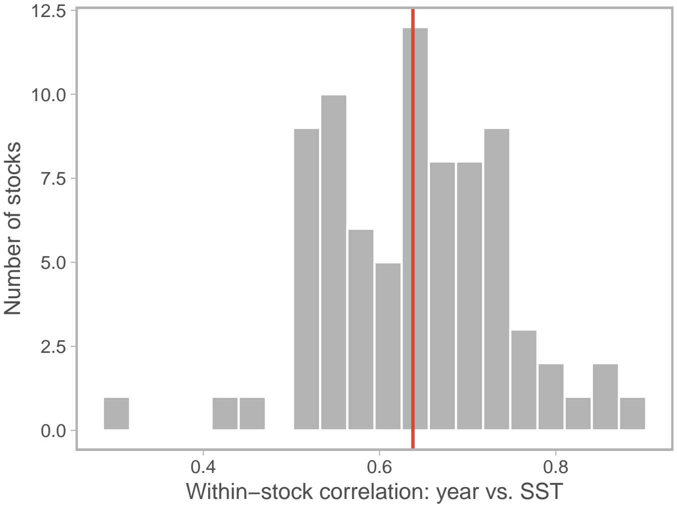


Figure S3: Distribution across the 79 stocks of the within-stock correlation between year and sea surface temperature (SST). The vertical red line marks the mean ($r = 0.64$); the median is $r = 0.65$ (range 0.30–0.89, all positive).

cally whether interannual deviations in temperature explain the interannual deviations in $B_0^{\text{sc}}$ left over after accounting for trend, rather than requiring the same trend/temperature split the main model cannot make. None of the 79 stocks showed a significant relationship (mean slope $= 0.012$; Supporting Information S3 Fig. S5), fewer than the $\approx 4$ expected by chance alone at $\alpha = 0.05$ with no real effect anywhere.

Overall, these results suggest that temperature does not explain a big part of the variation left over once a nonlinear stock-specific trend is accounted for, which in turn is driven by many factors, not only temperature.

#### Environmental covariates

Sea surface temperature was obtained from monthly ocean output (variable `tos`) of the CNRM-CM6-1-HR general circulation model, developed by CNRM-CERFACS (Centre National de Recherches Météorologiques; Centre Européen de Recherche et de Formation Avancée en Calcul Scientifique) as part of the Coupled Model Intercomparison Project Phase 6 (CMIP6) (Voldoire 2019a). Data for 1940 to 2014 were taken from the CMIP6 historical experiment (ensemble member r1i1p1f2); because the historical experiment ends in 2014, years from 2015 onward were taken from the SSP2-4.5 scenario run (ssp245) of the same model (Voldoire 2019b). SST was extracted on the model's native ocean grid over the Northeast Atlantic domain (35 to 80°N, 30°W to 30°E) and averaged from monthly to annual means at each grid cell. Grid cells were assigned to ICES statistical sub-divisions and annual averages were then acquired by sub-division. For each stock, the corresponding annual covariate was calculated as the mean across all ICES sub-divisions comprising

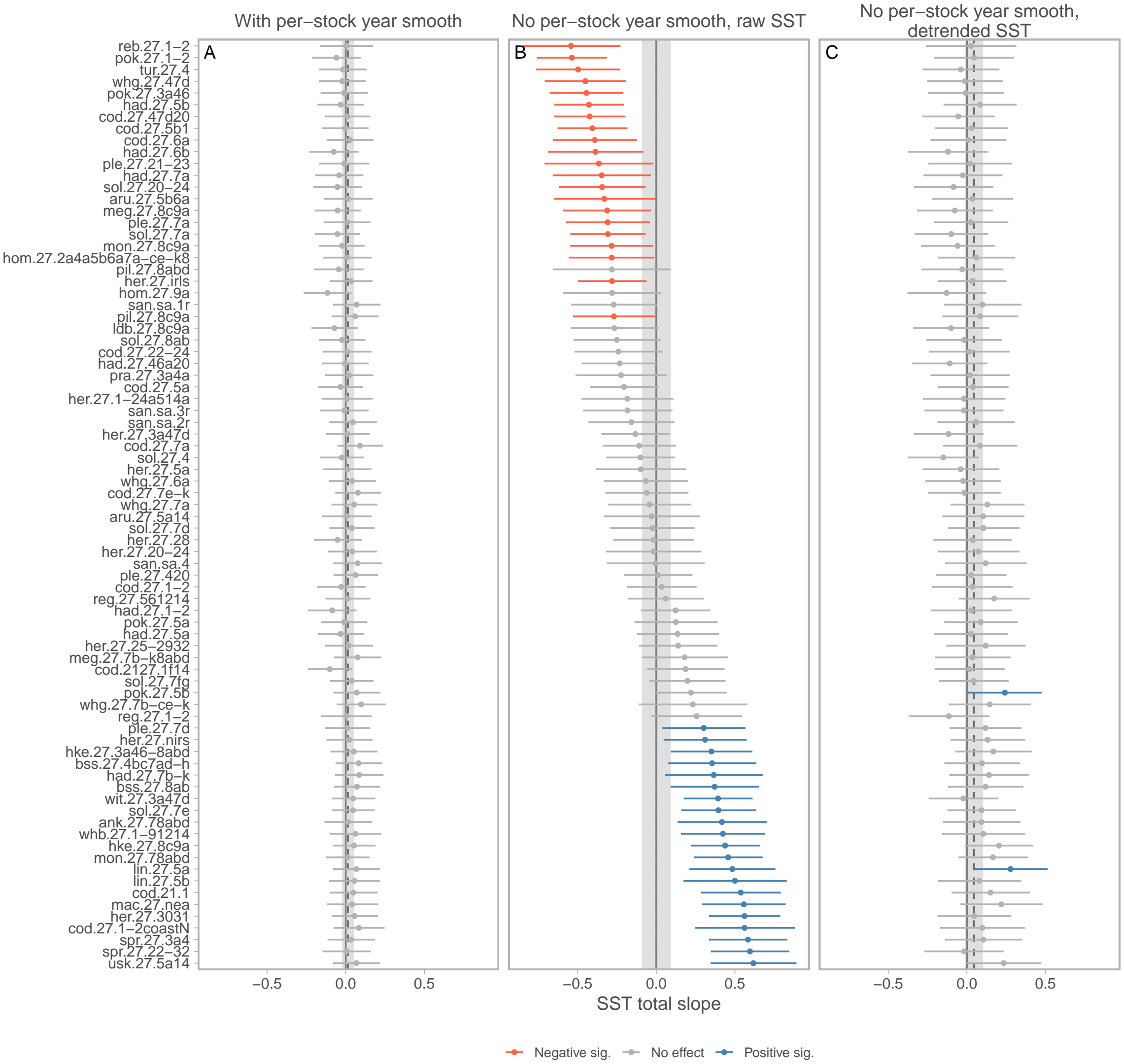


Figure S4: Per-stock total SST effect (population-average effect plus stock-specific random deviation, with 95% confidence intervals) on $B_0^{\text{sc}}$, estimated three ways. Panel A shows SST fitted as a stock-specific random slope alongside the stock-specific year smooth $f_{\text{stock}[i]}(\text{year}_t)$, as in the primary trend model. Panel B shows the same random-slope specification with $f_{\text{stock}[i]}(\text{year}_t)$ removed. Panel C shows the same as panel B, but with SST replaced by its within-stock detrended residuals. Points are colored by whether their 95% CI excludes zero (red: significant positive; blue: significant negative; grey: no effect); the grey band and dashed line mark each panel's population-average effect and its 95% CI. Stocks are ordered by their estimate in the middle panel and share that order across all three panels.

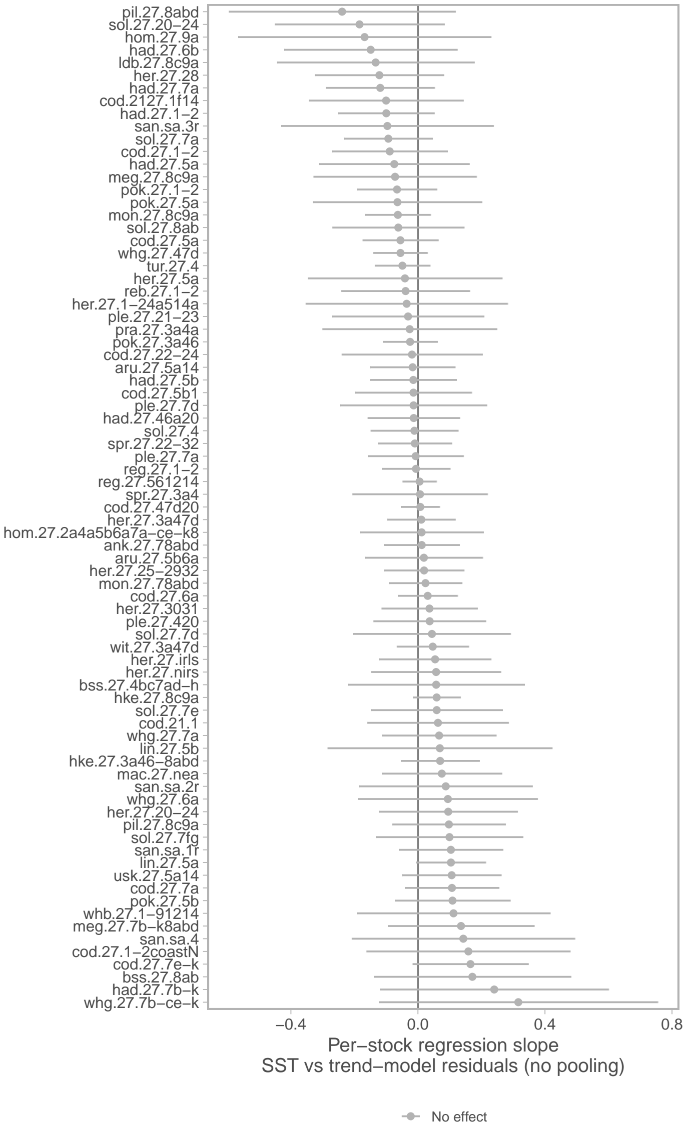


Figure S5: Per-stock regression slope of SST on the trend model’s residuals, fit independently for each stock with no pooling across stocks (95% confidence intervals). Points are colored by whether their 95% CI excludes zero (red: significant positive; blue: significant negative; grey: no effect). Stocks are ordered by their estimate.

that stock's assessment area, then lagged by one year (reflecting a hypothesized mechanism in which the prior year's conditions affect recruitment or growth realized in the following year's assessment) and scaled within stock.

### Supporting Information S4

#### Sensitivity to the start of the $B_0$ projection

Dynamic $B_0$ is obtained by projecting each stock forward without fishing from its first assessment year, which requires unfished numbers-at-age in that first year. These are not observed, since the assessment's first-year numbers-at-age are those of an already fished stock. In the main analysis, the projection starts from the unfished equilibrium numbers-at-age given the first year's weight, maturity and natural mortality and the fitted stock-recruitment curve, scaled by the stock's mean recruitment deviation. The alternative, used in the function `b0dyn()` from the R package `icesdata` (version 0.2.0) (ICES 2024), starts from the first-year numbers-at-age, but adds back fish removed by fishing based on the first year's fishing mortality. However, this does not account for fish that never recruited to the stock because spawning-stock biomass was reduced by fishing, and assumes that the first year's fishing mortality applied throughout each cohort's history. On the other hand, it maintains the cohort structure.

In the equilibrium start, the stock-recruitment curve is scaled by $k$ because the curve, fitted to log recruitment, predicts median rather than mean recruitment. Since the projection includes the recruitment deviations, an unscaled equilibrium would start below the projection's long-run average. The scaling is equivalent to a lognormal bias correction of the curve, as $k$ closely follows $e^{\sigma^2/2}$, where $\sigma$ is the standard deviation of the log recruitment deviations (Supporting Information S4 Fig. S6).

To choose between the numbers-at-age and equilibrium starts, we compared three different methods to initialize the $B_0$ projections. Because $B_0$ eventually converges irrespective of the initial numbers-at-age, as the cohorts present in the first year eventually die out, we used this to construct a self-test. For each stock, $B_0$ was first projected over the full series, and then restarted 30, 35, …, 55 years into the series with the same start, keeping only restarts with at least 10 years left (131 restarts from 45 stocks). By the restart year, the full-length projection no longer depends on its own start, and the test was comparing how well the different methods for initialization hit the unaffected $B_0$. We compared the numbers-at-age start, the unfished equilibrium start, and the unfished equilibrium start with mean recruitment-deviation scaling. Each start was compared with its own full-length projection. Using a common full-length reference instead changed the median restart-year differences by at most two percentage points, because the full-length projections converge regardless of the start. The closer a restarted projection starts to its full-length projection, and the faster it converges on it, the smaller the effect of first year numbers at age

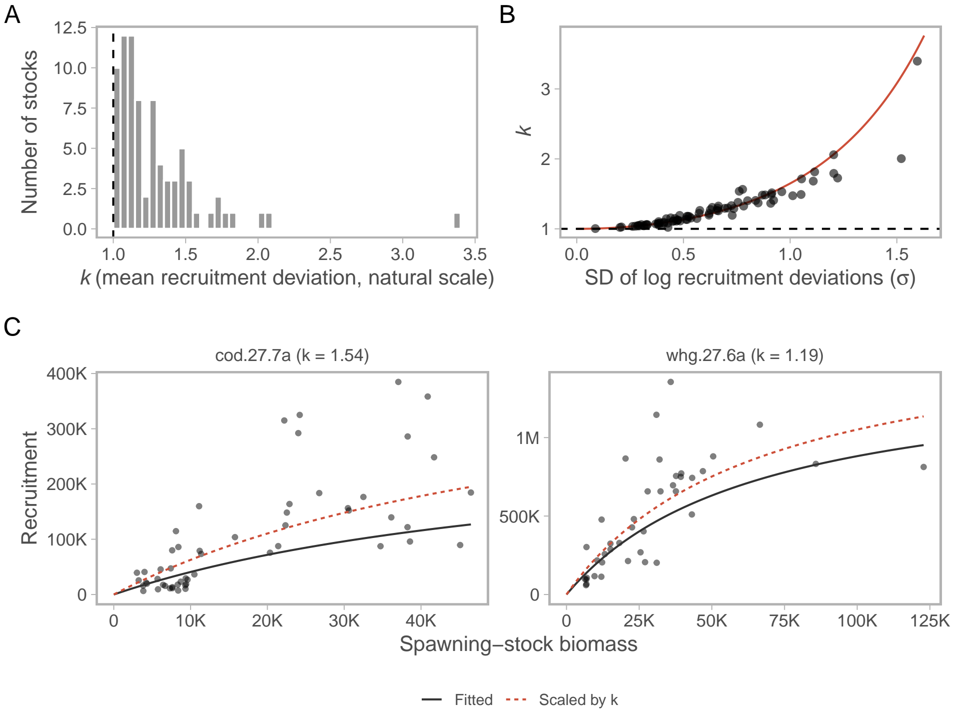


Figure S6: Scaling of the stock-recruitment curve in the unfished equilibrium start of the $B_0$ projection. (A) Distribution across the 79 stocks of $k$, the mean recruitment deviation on the natural scale. The dashed line marks $k = 1$ (no scaling). (B) $k$ against the standard deviation of the log recruitment deviations ($\sigma$). The red line is the mean of a lognormal variable with log-mean 0 and log-standard deviation $\sigma$, $e^{\sigma^2/2}$. (C) Recruitment against spawning-stock biomass for two example stocks, Irish Sea cod (*Gadus morhua*, cod.27.7a) and whiting (*Merlangius merlangus*) in 6a (whg.27.6a), with the fitted Beverton-Holt curve (solid) and the curve scaled by $k$ (dashed).

correction. The scaled equilibrium start started closest (median difference $-2\%$, vs. $-20\%$ for the unscaled equilibrium and $-53\%$ for the numbers-at-age start; Supporting Information S4 Fig. S7) and converged fastest (median 7, 8 and 11 years to come within 10% of the full-length projection, with 12%, 17% and 34% of restarts not within 10% by the end of the series; Supporting Information S4 Fig. S8).

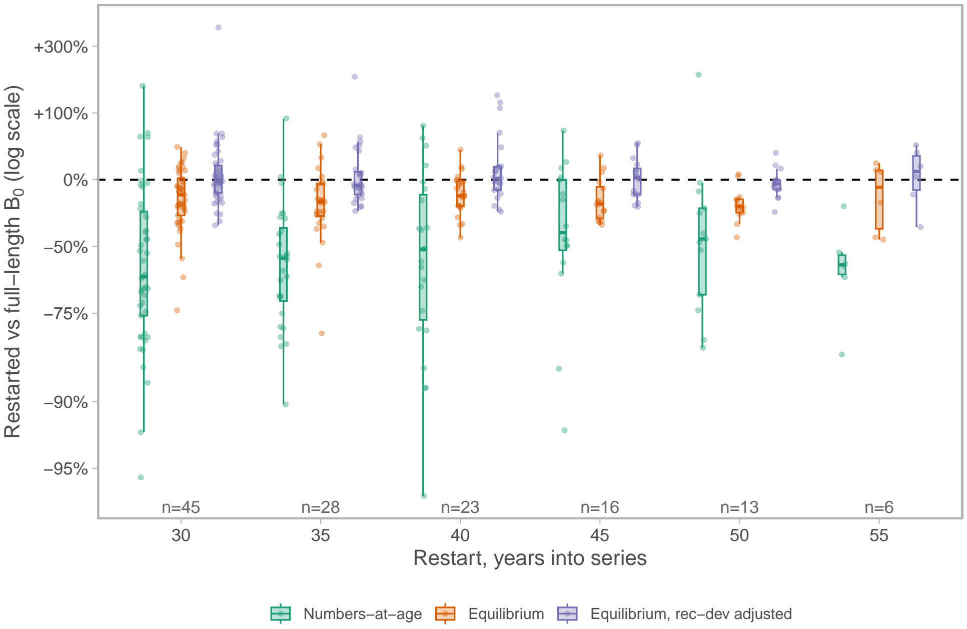


Figure S7: Difference between the restarted and the full-length $B_0$ projection in the restart year, $\log(\text{restarted}/\text{full-length})$ shown as percent difference on a log scale, for three starts of the projection, by restart year (years into the series). Each start is compared with its own full-length projection. Points are stocks and boxplots show the median and interquartile range; $n$ is the number of stocks with at least 10 years left after the restart. The dashed line marks no difference.

Using the method performing best on the self-test comes with the assumption that restarts 30–55 years into a series behave like the actual start of the series, although fishing before the first assessment year, the precision of the earliest assessment estimates, and how far the stock was from its unfished state may all differ. Moreover, only stocks with series long enough for the restarts could be tested. Therefore we also ran two sensitivity analyses, where we refitted the hierarchical GAM and recomputed the 1995–2019 percent change in $B_0$ as in the main analysis.

First, we removed the first 10 years of each stock's $B_0$ series, where the influence of the initialization assumption is largest. The 57 stocks whose trimmed series still cover 1995–2019 had near-identical percent changes in the two runs ($r = 0.998$; median $-9.0\%$ in the main run and $-6.7\%$ with the first 10 years removed), the same direction of change in 55 of 57 stocks, and the same classification (significant decrease, significant increase, or no change) in 54 of 57 stocks (Sup-

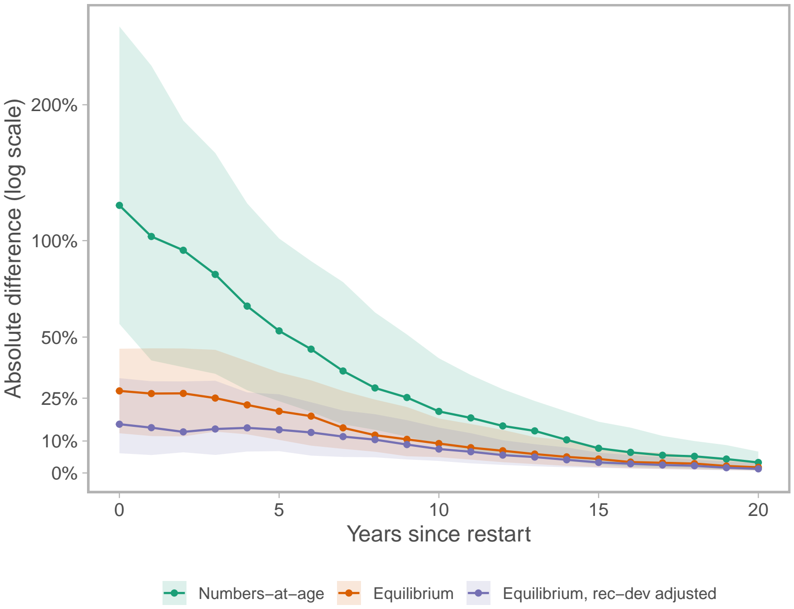


Figure S8: Convergence of the restarted $B_0$ projection on the full-length projection for three starts. The y-axis is the absolute log difference between the two, shown as percent difference on a log scale, in each year after the restart, pooled over stocks and restart years (131 restarts). Lines are medians and ribbons interquartile ranges. From 10 years after the restart, the number of restarts declines as series end.

porting Information S4 Fig. S9B). The global smooth kept its shape (correlation $0.97$ with the main run; Supporting Information S4 Fig. S9A).

Second, we replaced the equilibrium start with the numbers-at-age start. Because this start is too low (likely because the method corrects only for fish removed by fishing, not those never recruited), $B_0$ increases during the first decades of the projection as the stock recovers from it, and the global smooth increases until about 1990, whereas it is roughly flat over this period in the main run (Supporting Information S4 Fig. S10A). After 1995, when most series are past this burn-in period, the two starts largely agree: percent changes between 1995 and 2019 were strongly correlated across the 75 stocks (Spearman $r = 0.85$), with the same direction of change in 64 and the same classification in 61 stocks (Supporting Information S4 Fig. S10B). With the numbers-at-age start, the median change was smaller ($-10.5$% vs. $-14.0$%), fewer stocks declined significantly (39 vs. 43) and more increased (29 vs. 22), consistent with some series still recovering from the low start in 1995. Overall, the decline in $B_0$ between 1995 and 2019 in a majority of stocks does not depend on how the projection is started, while the global trend before 1990 does, which is why we use the equilibrium start that minimizes this transient.

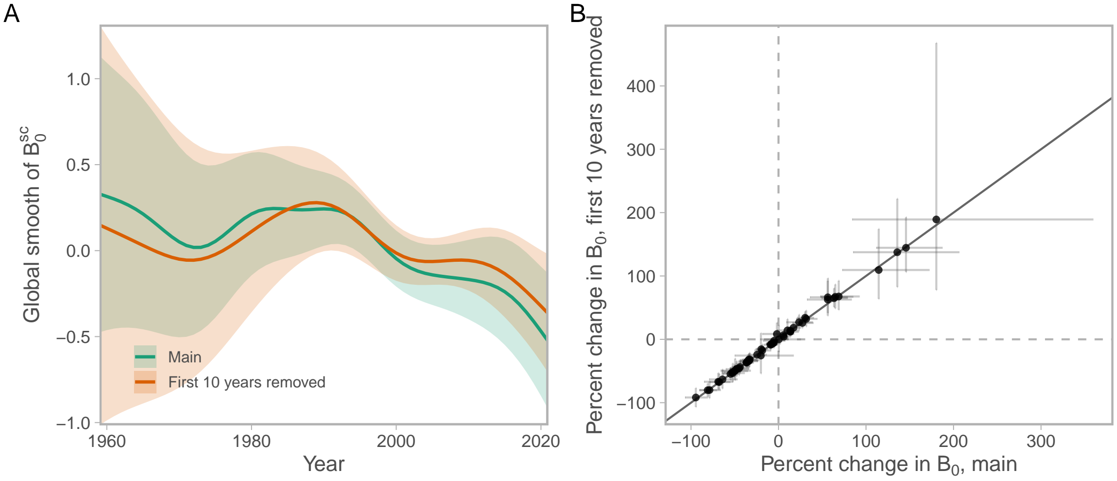



Figure S9: Sensitivity of the main results to removing the first 10 years of each stock’s $B_0$ projection. (A) Global smooth of $B_0^{\text{sc}}$ (95% confidence interval) from the main run and from the model refitted with the first 10 years of each stock removed. (B) Percent change in $B_0$ between 1995 and 2019 by stock (95% intervals) in the main run against the run with the first 10 years removed, for the 57 stocks covering 1995–2019 in both runs. The solid line is the 1:1 line.

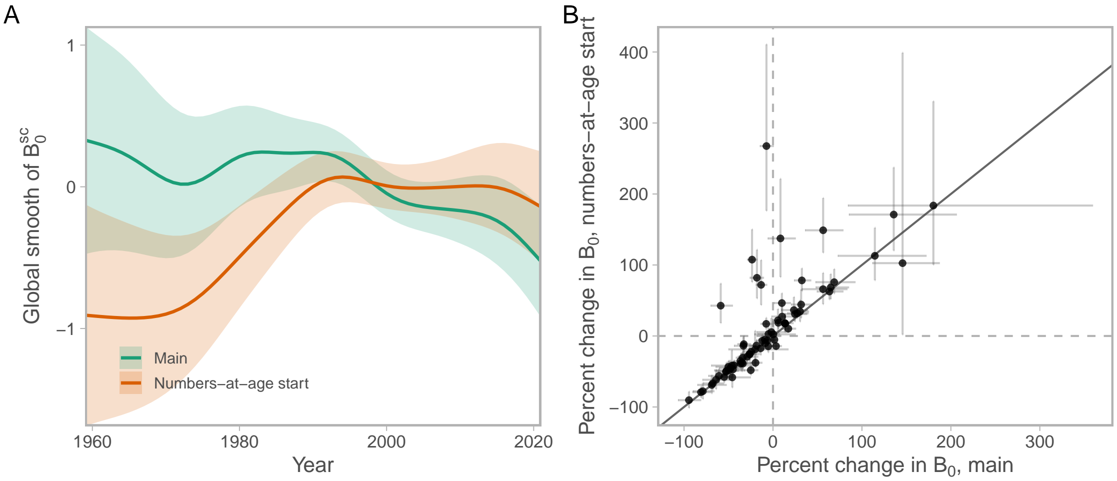


Figure S10: Sensitivity of the main results to the starting numbers-at-age of the $B_0$ projection. (A) Global smooth of $B_0^{\text{sc}}$ (95% confidence interval) from the main run (unfished equilibrium start, adjusted for the mean recruitment deviation) and from the model refitted with $B_0$ projected from the first-year numbers-at-age with fishing removed (as in `b0dyn()`). (B) Percent change in $B_0$ between 1995 and 2019 by stock (95% intervals) in the two runs, for the 75 stocks included in both. The solid line is the 1:1 line.

### Supporting Information References


Hartig, F. (2022) *DHARMa: Residual Diagnostics for Hierarchical (Multi-Level / Mixed) Regression Models.* URL https://CRAN.R-project.org/package=DHARMa. R package version 0.4.6.

ICES (2024) *icesdata: ICES Age-Structured Stock Assessment Data and Utilities.* R package version 0.2.0.

ICES (2026) ICES database of trawl surveys (DATRAS). Extraction 27 08 2026. ICES, Copenhagen. URL https://datras.ices.dk.

Kristensen, K. (2026) *RTMB: 'R' Bindings for 'TMB'.* URL https://CRAN.R-project.org/package=RTMB. R package version 1.9.

Mildenberger, T.K., Maioli, F. and Berg, C.W. (2026) Datrasextra: An r package for streamlined workflows with ices datras bottom-trawl survey data. *SoftwareX* **36**, 103108.

Thorson, J.T. (2020) Predicting recruitment density dependence and intrinsic growth rate for all fishes worldwide using a data-integrated life-history model. *Fish and Fisheries* **21**, 237–251.

Thorson, J.T., Maureaud, A.A., Frelat, R., Mérigot, B. *et al.* (2023) Identifying direct and indirect associations among traits by merging phylogenetic comparative methods and structural equation models. *Methods in Ecology and Evolution* **14**, 1259–1275.

Thorson, J.T., Munch, S.B., Cope, J.M. and Gao, J. (2017) Predicting life history parameters for all fishes worldwide. *Ecological Applications* **27**, 2262–2276.

Voldoire, A. (2019a) CNRM-CERFACS CNRM-CM6-1-HR model output prepared for CMIP6 CMIP historical.

Voldoire, A. (2019b) CNRM-CERFACS CNRM-CM6-1-HR model output prepared for CMIP6 ScenarioMIP ssp245.
